# Genetic variation in response to changes in reward value of cocaine in mice

**DOI:** 10.64898/2026.12.22.773378

**Authors:** Troy D. Wilcox, Udita Datta, Heidi Fisher, Leona H. Gagnon, Ashley A. Auth, Yura Kim Kling, Claudia M. Inman, Vivek M. Philip, Yavin Shaham, Lisa M. Tarantino, Jason A. Bubier, James D. Jentsch, Elissa J. Chesler

**Author notes:** Corresponding Author: Elissa J. Chesler The Jackson Laboratory 600 Main Street Bar Harbor ME 04609.

## Abstract

**Rationale:** The progression from initial cocaine intake to cocaine use disorder in people involves multiple behavioral processes that vary among individuals in a heritable manner. Mouse genetic studies can reveal the relations among heritable traits and their genetic architecture as a means of evaluating the biological influences on substance use disorders. Here we examine the genetics of cost-related decision making in drug self-administration.

**Objectives:** We characterized strain-level variation in cocaine-versus-food choice and persistence of cocaine seeking despite adverse consequences in a genetically diverse inbred mouse panel. We related these measures to previously characterized addiction-relevant traits.

**Methods:** After operant training for food or intravenous cocaine, we tested males and females of 48 Collaborative Cross strains for choice of food or cocaine, including response to delay in receiving reward. We then tested resistance to adverse consequences by pairing cocaine infusions with a probability of foot-shock.

**Results:** We found that cocaine choice and resistance to adverse consequences varied substantially across strains and were heritable. We found a significant interaction between strain and both delay and shock intensity, indicating genetic differences in how cost modulates reward value. Cocaine choice and punishment resistance correlated with one another and with cocaine self-administration acquisition, clustering as a shared dimension of cost-modulated reward value that was dissociable from locomotor activity, anxiety-like behavior, and cognition.

**Conclusions:** Choice of drug over natural rewards and persistence of drug seeking despite adverse consequences are hallmarks of human cocaine use disorder, and our studies identify these as heritable, genetically tractable components of addiction vulnerability distinct from other behavioral traits, amenable to further genetics and preclinical studies.

## Introduction

Cocaine use disorder (CUD) remains a major public health problem, contributing to morbidity, mortality, and economic costs worldwide (Fernàndez-Castillo et al. 2022; Pierce et al. 2018). No FDA-approved pharmacotherapies are available (Bentzley et al. 2021; Buchholz and Saxon 2019; Chan et al. 2019). CUD is characterized by persistent cocaine use despite adverse consequences and, in some cases, despite alternative, non-drug rewards (Gawin and Kleber 1986; McLellan et al. 2000). However, only a subset of people who initiate cocaine use develop addiction-like behaviors, indicating individual differences in vulnerability (Anthony et al. 1994; Fernàndez-Castillo et al. 2022; SAMHSA 2023). Twin, family, and genomic studies indicate that CUD vulnerability is heritable (Fernàndez-Castillo et al. 2022; Goldman et al. 2005; Sun et al. 2020). Genetically diverse animal models can help identify biological mechanisms underlying addiction-relevant phenotypes under controlled drug exposure conditions (Saul et al. 2019).

Intravenous self-administration (IVSA) is a gold-standard model of cocaine reinforcement and drug taking, with face, construct, and predictive validity (Brady 1991; Dickson et al. 2016; Slosky et al. 2022; Spanagel 2017; Valles et al. 2022). Laboratory animals perform operant responses to receive intravenous cocaine, modeling voluntary drug intake in humans (Dickson et al. 2025). However, standard IVSA primarily measures cocaine reinforcement and does not capture key features of addiction, including drug use despite alternative rewards (Banks and Negus 2017; Griffiths et al. 1975; Venniro et al. 2020) or adverse consequences (Deroche-Gamonet et al. 2004; Everitt and Robbins 2005; Grove and Schuster 1974; Lüscher et al. 2020). Choice and punishment procedures address these limitations by testing drug taking when alternatives are available or cocaine taking is paired with adverse consequences (Banks and Negus 2017; Venniro et al. 2020).

Choice procedures measure the relative value of cocaine by allowing subjects to choose between cocaine and non-drug rewards, typically food or a sweet solution (Griffiths et al. 1975). Laboratory animals often prefer food or social rewards, making persistent cocaine choice relatively uncommon (Ahmed 2010; Cantin et al. 2010; Lenoir et al. 2007; Venniro and Shaham 2020; Venniro et al. 2021). Punishment procedures measure continued responding for cocaine when drug taking is paired with an aversive consequence (Deroche-Gamonet et al. 2004; Pelloux et al. 2007; Pelloux et al. 2018; Vanderschuren and Everitt 2004). Thus, choice imposes an opportunity cost (forfeiting a non-drug reward), whereas punishment imposes a direct adverse consequence (Ahmed 2010; Banks and Negus 2012; Canchy et al. 2021; Pelloux et al. 2015).

These procedures provide complementary measures of addiction-like behavior beyond drug self-administration. However, little is known about the heritability of cocaine choice and punishment resistance or whether they represent distinct dimensions of addiction vulnerability. Findings from other addictive drugs are mixed: alcohol versus sweet-solution choice was associated with punishment resistance (Augier et al. 2018), whereas methamphetamine versus social-reward choice was not associated with punishment resistance (Venniro et al. 2018).

The Collaborative Cross (CC) is a genetic reference population comprising recombinant inbred mouse strains derived from eight genetically diverse founder strains. It captures genetic diversity more representative of human populations (Chesler et al. 2008; Churchill et al. 2004) and enables systematic analysis of natural genetic variation and correlations among traits measured within and across studies (Keele 2023; Keele et al. 2019; Saul et al. 2019; Soller et al. 2019).

Previous large-scale behavioral surveys through the Center for Systems Neurogenetics of Addiction (CSNA) identified heritable variation in cocaine self-administration acquisition and initial performance, locomotor sensitization, conditioned reinforcement, exploratory and anxiety-like behavior, reinforcement learning, and behavioral flexibility in the CC strains (Bailey et al. 2021, 2023; Dickson et al. 2025; Schoenrock et al. 2020, 2022, 2025). Here, we examined genetic variation in cocaine choice over a natural reward and persistence of cocaine self-administration despite punishment across CC strains. We hypothesized that both behaviors would show substantial heritable variation and share overlapping and distinct relationships with previously characterized addiction-relevant phenotypes, providing insight into the genetic architecture of addiction-related decision making beyond drug intake.

## Methods

### Animals

Male and female mice aged 9–24 weeks from 48 Collaborative Cross (CC, Table 1) strains (n = 4–13 mice started per strain, mean = 8.29) were obtained from The Jackson Laboratory Genetic Resources Science Repository (Bar Harbor, ME). Mice were group-housed by sex (typically 2–5 per cage) in duplex polycarbonate cages, then singly housed one week prior to the procedures outlined below. The mice were kept in a climate-controlled room on a 12:12 light-dark cycle with lights on at 6:00 AM. All testing occurred during the light cycle. Mice had free access to food (NIH31 5K52 chow, LabDiet/PMI Nutrition, St. Louis, MO) and acidified water when in their home cages. Cages were changed biweekly. Environmental enrichment included Nestlets and Shepherd Shacks in each cage. All procedures were conducted in accordance with guidelines approved by the Institutional Animal Care and Use Committee (IACUC).

**Table 1:** Sample Size.

| **Choice and Punishment Sample Size** |  |  |  |  |  |
|  | **Total Mice Started** |  | **Completed** |  |  |
| **Strain** | **Female** | **Male** | **Female** | **Male** |  |
|---|---|---|---|---|---|
| **CC001/UncJ** | 5 | 4 | 2 | 3 | RRID:IMSR_JAX:021238 |
| **CC002/UncJ** | 3 | 3 | 3 | 3 | RRID:IMSR_JAX:021236 |
| **CC003/UncJ** | 5 | 6 | 3 | 2 | RRID:IMSR_JAX:021237 |
| **CC004/TauUncJ** | 6 | 6 | 2 | 2 | RRID:IMSR_JAX:020944 |
| **CC005/TauUncJ** | 3 | 3 | 3 | 2 | RRID:IMSR_JAX:020945 |
| **CC006/TauUncJ** | 4 | 4 | 3 | 3 | RRID:IMSR_JAX:022869 |
| **CC007/UncJ** | 5 | 5 | 3 | 3 | RRID:IMSR_JAX:029625 |
| **CC008/GeniUncJ** | 6 | 3 | 2 | 3 | RRID:IMSR_JAX:026971 |
| **CC009/UncJ** | 3 | 4 | 3 | 3 | RRID:IMSR_JAX:018856 |
| **CC010/GeniUncJ** | 3 | 3 | 2 | 3 | RRID:IMSR_JAX:021889 |
| **CC011/UncJ** | 4 | 4 | 3 | 4 | RRID:IMSR_JAX:018854 |
| **CC012/GeniUncJ** | 5 | 4 | 3 | 4 | RRID:IMSR_JAX:028409 |
| **CC013/GeniUncJ** | 4 | 3 | 2 | 3 | RRID:IMSR_JAX:021892 |
| **CC015/UncJ** | 5 | 4 | 3 | 3 | RRID:IMSR_JAX:018859 |
| **CC016/GeniUncJ** | 5 | 3 | 3 | 3 | RRID:IMSR_JAX:024684 |
| **CC017/UncJ** | 4 | 3 | 2 | 3 | RRID:IMSR_JAX:022870 |
| **CC018/UncJ** | 3 | 4 | 3 | 3 | RRID:IMSR_JAX:021890 |
| **CC019/TauUncJ** | 7 | 6 | 3 | 3 | RRID:IMSR_JAX:021894 |
| **CC023/GeniUncJ** | 4 | 5 | 3 | 3 | RRID:IMSR_JAX:025131 |
| **CC024/GeniUncJ** | 3 | 4 | 3 | 3 | RRID:IMSR_JAX:021891 |
| **CC025/GeniUncJ** | 6 | 3 | 2 | 3 | RRID:IMSR_JAX:018857 |
| **CC026/GeniUncJ** | 4 | 4 | 4 | 3 | RRID:IMSR_JAX:024685 |
| **CC027/GeniUncJ** | 3 | 4 | 3 | 3 | RRID:IMSR_JAX:025130 |
| **CC028/GeniUncJ** | 4 | 5 | 3 | 3 | RRID:IMSR_JAX:025126 |
| **CC029/UncJ** | 4 | 4 | 3 | 3 | RRID:IMSR_JAX:026972 |
| **CC030/GeniUncJ** | 5 | 3 | 3 | 3 | RRID:IMSR_JAX:025426 |
| **CC032/GeniUncJ** | 4 | 7 | 1 | 3 | RRID:IMSR_JAX:020946 |
| **CC033/GeniUncJ** | 3 | 4 | 3 | 3 | RRID:IMSR_JAX:025910 |
| **CC035/UncJ** | 3 | 3 | 1 | 2 | RRID:IMSR_JAX:024073 |
| **CC036/UncJ** | 5 | 6 | 3 | 3 | RRID:IMSR_JAX:025127 |
| **CC037/TauUncJ** | 3 | 3 | 3 | 3 | RRID:IMSR_JAX:025423 |
| **CC040/TauUncJ** | 5 | 6 | 3 | 3 | RRID:IMSR_JAX:023831 |
| **CC041/TauUncJ** | 4 | 4 | 3 | 3 | RRID:IMSR_JAX:021893 |
| **CC043/GeniUncJ** | 2 | 2 | 0 | 2 | RRID:IMSR_JAX:023828 |
| **CC044/UncJ** | 4 | 4 | 2 | 3 | RRID:IMSR_JAX:026426 |
| **CC051/TauUncJ** | 4 | 5 | 3 | 3 | RRID:IMSR_JAX:021897 |
| **CC057/UncJ** | 3 | 3 | 2 | 1 | RRID:IMSR_JAX:024683 |
| **CC058/UncJ** | 3 | 3 | 2 | 3 | RRID:IMSR_JAX:027298 |
| **CC059/TauUncJ** | 5 | 7 | 3 | 3 | RRID:IMSR_JAX:025125 |
| **CC060/UncJ** | 6 | 5 | 4 | 2 | RRID:IMSR_JAX:026427 |
| **CC061/GeniUncJ** | 4 | 4 | 3 | 3 | RRID:IMSR_JAX:023826 |
| **CC068/TauUncJ** | 3 | 4 | 3 | 2 | RRID:IMSR_JAX:025908 |
| **CC074/UncJ** | 6 | 6 | 2 | 3 | RRID:IMSR_JAX:018855 |
| **CC075/UncJ** | 4 | 5 | 3 | 3 | RRID:IMSR_JAX:027293 |
| **CC078/TauUncJ** | 5 | 3 | 3 | 3 | RRID:IMSR_JAX:025989 |
| **CC079/TauUncJ** | 1 | 3 | 1 | 3 | RRID:IMSR_JAX:025990 |
| **CC080/TauUncJ** | 5 | 5 | 2 | 0 | RRID:IMSR_JAX:025988 |
| **CC084/TauJ** | 3 | 4 | 3 | 3 | RRID:IMSR_JAX:028923 |

### Intravenous surgery

As previously described (Binh Tran et al. 2023; Dickson et al. 2025), a silicone catheter (CNC-2/3S-082109E/12, Access Technologies, Skokie, IL) was implanted into the right jugular vein under isoflurane anesthesia with analgesia (buprenorphineXR, local bupivacaine). The catheter was advanced approximately 10-12 mm into the vessel, secured with silk sutures, and patency was verified by aspiration of blood followed by saline flush. The catheter was tunneled subcutaneously to the interscapular region and connected to a single-channel vascular access button (VAB62SMBS/25, Instech Laboratories) and externalized. All procedures were conducted using aseptic technique in accordance with established rodent survival surgery standards and institutional protocols (Jackson Laboratory, RTP.AWC.123). Mice were monitored daily to ensure recovery and catheter integrity. Catheters were flushed with ∼100 µL sterile saline followed by a lock of ∼10 µL heparinized glycerolsolution (500 IU/mL heparin in 50% glycerol). Surgical loss occurred in 13.1% of females and 17.9% of males for a variety of reasons, including failure to recover from anesthesia, poor incision healing, and non-patent catheters, while loss after recovery and during testing occurred in 24.1% of females and 15.4% of males for a variety of reasons, including health related, loss of catheter patency, and broken ports.

Each day prior to placement in the test chamber, catheter patency was confirmed with a 20 µL bolus injection of heparinized saline (100 units/mL). At the conclusion of each session, immediately upon removal from the chamber, mice received Baytril (enrofloxacin, 22.7 mg/kg, diluted 1:1 in saline, 2 µL/g body weight) to prevent bacterial infection, followed by a 20 µL heparin lock (100 units/mL) to maintain catheter patency until the next session. At the conclusion of the study, following the final testing session, catheter patency was confirmed with Brevital (methohexital, 5 mg/kg, 100 µL).

### Apparatus

The choice and punishment procedure was conducted in Med Associates operant conditioning chambers (307 W), with each chamber housed inside a sound-attenuating cubicle (ENV-022MD). Each chamber was fitted with a stainless-steel grid floor capable of delivering foot shock (ENV-307W-QD). Each chamber contained three retractable response levers (ENV-310 W): two active levers were positioned on the front wall, one assigned to food reinforcement (right) and the other to cocaine reinforcement (left), while a third, inactive lever was positioned on the opposite wall. A stimulus light (ENV-321 W) and a house light (ENV-315 W; bulb: Chicago Miniature Lighting, LLC, CM1829) were positioned above each active lever; neither light type was present above the inactive lever.

Food pellets (20 mg; TestDiet, Catalog #1811142; 12.7% fat, 66.7% carbohydrate, 20.6% protein) were delivered by a pellet dispenser (ENV-203-20) situated outside the chamber, dropping pellets into a food hopper (ENV-303W) positioned centrally on the front wall, between the two active levers. Cocaine infusions were delivered via a pump (PHM-100; 0.05 RPM) housed within the sound-attenuating cubicle but outside the chamber itself. Footshock was delivered through the grid floor by a scrambled shock generator (ENV-413C). Chamber operation and data acquisition used Med Associates control units running MED-PC IV software (RRID: SCR_012156), with task programs written in MEDState notation; these programs are available at https://github.com/TheJacksonLaboratory/CSNA/tree/master/analysis/ChoicePunishment.

Unless otherwise noted, infusion hardware was obtained from Instech Laboratories. A single-channel, 25-gauge plastic swivel (375/25PS) was suspended from a counterbalanced lever arm (SMCLA/MED) fixed to the chamber’s top panel. Polyethylene tubing (BTPE-25) linked a 60 mL syringe (Becton Dickinson), seated in the infusion pump, to the swivel, and separately connected the swivel to the animal’s catheter port.

### Choice and punishment procedure

To assess whether mice differed in their preference for drug versus natural reinforcers, a multi-stage choice procedure based on Madsen and Ahmed (2015) was used. This procedure consisted of six phases in the following order: shaping (Days 1-2), food training (Days 3-10 and 21-23), surgery/recovery (Days 11-20), cocaine IVSA training (Days 24-26, 28-30, 32-34, 36-38, and 50-52), choice testing (Days 27, 31, 35, and 39-41), delayed choice (Days 42-49), and punishment testing (Days 53-60; Online Resource 1, Fig. S4). Mice were tested in the operant chambers described above; responses on the inactive lever were recorded but had no programmed consequences. Lever assignment was fixed rather than randomized across mice, with the left lever always corresponding to cocaine and the right lever always corresponding to food. This design does not allow us to fully rule out a side bias as a contributing factor in choice behavior. During single-choice phases (shaping, food training, cocaine IVSA training, and punishment), only the lever associated with the available reward was extended. In contrast, during choice testing, both active levers were extended.

The shaping phase establishes the basic contingency between lever presses and rewards and consists of two days (Day 1-2) with 1-h shaping sessions. During these sessions, mice were placed into operant chambers with the active lever extended and stimulus lights on. Pressing the active lever within 2 min led to illumination of the cue light, receipt of a single food pellet, and the start of a 20-s timeout, during which the house light was extinguished, and any lever presses were recorded but had no consequence. If the 2-min period elapsed without a response, the cue lights were illuminated, and a food pellet was released into the magazine, followed by a timeout, ensuring that all mice experienced the reward and the associated cues, even if they did not initially press the lever.

Phase I of food training consisted of eight daily (Days 3-10), 1-h sessions, during which mice were required to press the active lever to receive a food pellet (no automatic delivery). Phase II of food training commenced after jugular vein catheterization and a further 10 days of recovery. During this 3-day phase (Days 21-23), mice were placed into the operant chamber, and the IVSA tether was connected to a saline-filled syringe in the infusion pump. Although the mice did not receive any infusions during this phase, mice acclimated to the tether connection. Mice had to press the active lever to receive food, reinforcing the association of active lever press and food pellet delivery.

Mice were next trained to self-administer cocaine during 3 daily (Days 24-26, 28-30, 32-34, 36-38, and 50-52) 2-h sessions, on a fixed-ratio 1 (FR1) schedule of reinforcement and a 0.32 mg/kg/infusion reinforcer (following the IVSA procedures described above). This dose elicited the highest response rate in the founder strain dose-response study (Dickson et al. 2025). The infusion pump delivered 9.03 µl/s of cocaine solution when engaged. Mice were weighed weekly, and the cocaine dose was adjusted for body weight by varying infusion time (100 ms/g).

Following three days of cocaine IVSA training, a one-day choice test on Day 27 assessed preference between drug and food. Choice sessions used the FR1 schedule and 0.32 mg/kg/infusion of cocaine or a food pellet. During this 2-h session, consisting of 15 8-min trials, both active levers and associated stimulus lights were available to allow mice to select either reinforcer or neither. If a mouse chose either the food or cocaine lever, the outcome was delivered followed by a timeout. If a mouse did not press either active lever for 6 min during a trial, the trial was recorded as an omission; in response, a timeout occurred, and the mouse moved to the next 8-min trial. After the one-day choice trial, mice underwent 4 repeating 4-day choice cycles, a total of 16 sessions on Days 27, 31, 35, and 39-41.

During these cycles, IVSA sessions occurred on Days 24-26, and a choice trial occurred on Day 27. This resulted in a total of 12 cocaine IVSA sessions and 4 choice trials. For the next eight days (Days 42-49), mice underwent daily 2-h delayed-choice trials in which an equivalent delay was imposed between a lever press and outcome delivery on both the cocaine and food levers, to assess sensitivity to delays in reward delivery and its influence on cocaine choice. Every two days, the length of delay increased (15, 30, 45, 60 s) for both reward options. Because palatable food is immediately rewarding but cocaine has a delayed onset following infusion, imposing an equivalent delay before both reward types was intended to lower the relative salience of the food reinforcer compared to the cocaine infusion, thereby providing a more sensitive test of preference between the two outcomes (Canchy et al. 2021; Venniro et al. 2021).

After the final delayed choice session, the mice underwent 3 days (Days 50-52) of cocaine training followed by a punishment phase to model drug-seeking behavior despite adverse consequences (Krasnova et al. 2014; Pelloux et al. 2007; Venniro et al. 2018). Cocaine punishment sessions lasted 2 h each day. Each punishment session began with illumination of the house light and extension of the two response levers. Pressing the active lever resulted in a cocaine infusion and illumination of the stimulus light for 5 s. Each press on the active lever was associated with a 50% chance of receiving a contingent 500-ms footshock. This was followed by a 20-s timeout. Throughout the entire session, presses on the inactive lever were recorded but had no programmed consequences, ensuring that any lever-pressing behavior was specifically directed towards obtaining cocaine despite the 50% probability of foot shock. Each testing day, the shock intensity increased by 0.05 mA, starting at 0 mA and reaching 0.35 mA on Day 60. This tested how escalating punishment influenced lever pressing for cocaine. The number of active and inactive lever presses were recorded in each session Additionally, the number of infusions and the time (s) between a footshock and the next active lever press were collected to construct a shock-response curve to estimate how punishment affected drug-seeking behavior.

### Statistical methods

Analyses were conducted in R (v4.5.2; R Core Team 2026; RRID:SCR_001905). Session-level data were merged with subject metadata, and analyses were conducted on complete cases. For food training and cocaine IVSA training, subject-level measures consisted of the total number of food rewards or cocaine infusions, respectively, summed across the corresponding sessions. One strain, CC068, failed to reliably acquire the operant response required for subsequent testing, as indicated by near-zero average food and cocaine rewards during training; it was therefore excluded from analysis of the choice and punishment stages. For cocaine-food choice testing, average cocaine choice per trial and omission rate per trial were calculated for each subject at each reward-delay condition by averaging values across the two sessions completed at that delay. For punishment testing, active and inactive response counts were calculated for each subject at each shock-intensity condition. To characterize behavioral changes across reward delays in the choice task and across shock intensities in the punishment task, area under the curve (AUC) values were calculated using the PKNCA package in R (Denney et al. 2015), and subject-specific slopes were estimated by fitting linear regression models with the lm function from the stats package (Online Resource 1, Figs. S2a and S3a illustrate how AUC and slope were derived for the delayed-choice and punishment procedures, respectively).

To examine within-subject changes over time and across experimental conditions while accounting for the non-independence of repeated observations from the same subjects, repeated-measures analyses were conducted using Poisson generalized linear mixed models (GLMMs) across sessions, delays, and shock intensities, with a random intercept for subject to account for within-subject correlations, implemented using the glmer function in the lme4 (RRID:SCR_015654) package in R (Bates et al. 2015). Poisson models were selected due to the count-based nature of the outcome variables. In analyses of choice and punishment data, the log of total trials or responses was included as an offset to model response rates. Z-scores of continuous predictors (e.g., delay) were calculated prior to analysis using the scale function in the stats package in R. Fixed effects included strain and sex, as well as delay or shock intensity and their interactions with strain. Model comparisons were conducted using nested likelihood ratio tests (LRTs; X² tests), comparing reduced models to models containing additional fixed effects, implemented using the anova function in R. Broad-sense heritability (H²) was estimated for each rank-based inverse normal transformed measure, pooled across sexes, as σ²strain / (σ²strain + σ²residual), using variance components from a random-intercept model for strain fit by restricted maximum likelihood with lmer (Bates et al. 2015; Table 2).

**Table 2:** Heritability.

| **Measure** | **Heritability** |
|---|---|
| Delayed Choice: AUC % Drug | 0.25 |
| Delayed Choice: AUC % Omissions | 0.45 |
| Delayed Choice: Slope % Drug | 0.14 |
| Delayed Choice: Slope % Omissions | 0.20 |
| Delayed Choice: % Drug (0 s Delay) | 0.16 |
| Delayed Choice: % Drug (60 s Delay) | 0.24 |
| Delayed Choice: % Omissions (0 s Delay) | 0.39 |
| Delayed Choice: % Omissions (60 s Delay) | 0.43 |
| Punishment: AUC Active Lever | 0.41 |
| Punishment: AUC Inactive Lever | 0.44 |
| Punishment: Slope Active Lever | 0.17 |
| Punishment: Slope Inactive Lever | 0.21 |
| Punishment: Active Lever Presses (0 mA) | 0.35 |
| Punishment: Active Lever Presses (0.35 mA) | 0.24 |
| Punishment: Inactive Lever Presses (0 mA) | 0.34 |
| Punishment: Inactive Lever Presses (0.35 mA) | 0.41 |
| Food Training: Rewards | 0.43 |
| Drug Training: Infusions | 0.38 |

Correlation and principal component analyses (PCA) were conducted using strain-level summary data to examine relationships among behavioral measures across choice, punishment, and other previously reported studies of addiction-related and predisposing phenotypes, including novelty seeking, novelty response, acute response to cocaine, locomotor sensitization, impulsivity, anxiety, and exploratory behavior. For each variable, subject-level data were averaged within strain to generate strain means. Analyses were restricted to strains with complete data across included variables. These complementary approaches enabled assessment of both pairwise associations and higher-order patterns of covariance across behavioral traits. To characterize higher-order covariance among behavioral traits, PCA was performed on the strain-level dataset using the prcomp (RRID:SCR_014676) function in R. Prior to PCA, variables were mean-centered and standardized (z-scored) to account for differences in measurement scale using the scale function. A subset of choice and punishment variables (AUC and slope measures) was retained to reduce redundancy while preserving key behavioral dimensions. PCA was conducted with centering and scaling enabled.

The proportion of variance explained by each principal component was assessed using scree plots generated with the fviz_eig function in the factoextra (RRID:SCR_016692) package (Kassambara and Mundt 2020). Variable contributions to each component were evaluated based on loading coefficients extracted from the PCA rotation matrix, and the top contributing traits were identified by ranking loadings according to their absolute magnitude. PCA results were visualized using a biplot of the first two principal components (PC1 and PC2), generated using custom code in the ggplot2 (RRID:SCR_014601) package (Wickham 2016).

Pairwise associations were then assessed using Spearman rank correlations computed across the same set of variables included in the PCA. Correlation coefficients (Spearman’s) and corresponding p-values were calculated using the corr.test function in the psych (RRID:SCR_021744) package in R (Revelle 2026). To control for multiple comparisons, p-values were adjusted using the Benjamini–Hochberg false discovery rate (FDR) correction.

Correlation matrices were visualized as heatmaps displaying the upper triangle of the matrix using the corrplot function in the corrplot package and complementary custom visualizations generated with the ggplot2 package (Wei and Simko 2021). Color scales were centered at zero to distinguish positive and negative associations. Correlation coefficients were overlaid within each cell, and statistical significance was indicated using symbol annotations based on adjusted p-values.

## Results

### Food and cocaine IVSA training

We observed a significant amount of strain-dependent variation in the average food pellets earned during the final two days of food training (Online Resource 1, Fig. S1a). Likelihood ratio test results for all models are given in Table 3. After accounting for the random effect of subject, we found a significant effect of strain on the number of food rewards (X² = 196.12, df = 47, p < 2.2 x 10□¹□). Adding sex to the model did not improve model fit, indicating no significant main effect of sex on food rewards (X² = 1.204, df = 1, p = 0.273). However, we did find a significant strain by sex interaction (X² = 84.598, df = 45, p = 0.0003), indicating that the effect of sex on food rewards varied by strain. The strains varied widely with food rewards ranging from near zero (eg., CC068, which failed to acquire the operant response and was excluded from analysis of the choice and punishment stages) to near the maximum of 60 food rewards (e.g., CC029). We estimated heritability for the number of food rewards during food training to be 0.43 (Table 2), indicating a sizable genetic influence.

**Table 3:** Likelihood ratio test results for strain, sex, delay, shock intensity and their interactions.

| **Phase** | **Measure** | **Effect_tested** | **DF** | **Chi_square** | **p_value** |
|---|---|---|---|---|---|
| Food Training | FoodRewards (final 2 days) | Strain | 47 | 196.12 | < 2.2e-16 |
| Food Training | FoodRewards (final 2 days) | Sex | 1 | 1.2041 | 0.2725 |
| Food Training | FoodRewards (final 2 days) | Strain x Sex interaction | 45 | 84.598 | 0.0003 |
| Drug Training | Infusions (final 2 days) | Strain | 47 | 209.66 | < 2.2e-16 |
| Drug Training | Infusions (final 2 days) | Sex | 1 | 0.2779 | 0.5981 |
| Drug Training | Infusions (final 2 days) | Strain x Sex interaction | 45 | 86.236 | 0.0002 |
| Choice | Drug choices | Delay | 1 | 318.71 | < 2.2e-16 |
| Choice | Drug choices | Strain | 46 | 121.56 | 9.67e-09 |
| Choice | Drug choices | Strain x Delay interaction | 46 | 162.5 | 6.50e-15 |
| Choice | Drug choices | Sex | 1 | 1.81 | 0.1786 |
| Choice | Drug choices | Strain x Sex interaction | 44 | 89.623 | 5.89e-05 |
| Choice | Omissions | Delay | 1 | 95.06 | < 2.2e-16 |
| Choice | Omissions | Strain | 46 | 190.78 | < 2.2e-16 |
| Choice | Omissions | Strain x Delay interaction | 46 | 228.44 | < 2.2e-16 |
| Choice | Omissions | Sex | 1 | 0.52 | 0.4701 |
| Choice | Omissions | Strain x Sex interaction | 44 | 109.29 | 1.78e-07 |
| Punishment | Active lever presses | Shock intensity | 1 | 12999 | < 2.2e-16 |
| Punishment | Active lever presses | Strain | 46 | 99.525 | 8.17e-06 |
| Punishment | Active lever presses | Strain x Shock intensity interaction | 46 | 3622.2 | < 2.2e-16 |
| Punishment | Active lever presses | Sex | 1 | 1.2465 | 0.2642 |
| Punishment | Active lever presses | Strain x Sex interaction | 43 | 57.322 | 0.07075 |
| Punishment | Inactive lever presses | Shock intensity | 1 | 14222 | < 2.2e-16 |
| Punishment | Inactive lever presses | Strain | 46 | 125.97 | 2.29e-09 |
| Punishment | Inactive lever presses | Strain x Shock intensity interaction | 46 | 4442.3 | < 2.2e-16 |
| Punishment | Inactive lever presses | Sex | 1 | 0.0155 | 0.9011 |
| Punishment | Inactive lever presses | Strain x Sex interaction | 43 | 53.758 | 0.1259 |

Cocaine IVSA also showed significant strain-dependent variation (Online Resource 1, Fig. S1b). After accounting for the random effect of subject, there is a significant effect of strain on the number of cocaine (X² = 209.66, df = 47, p < 2.2 x 10□¹□). Adding sex to the model did not improve model fit, indicating no significant main effect of sex on the number of infusions (X² = 0.278, df = 1, p = 0.5981). However, we did find a significant strain by sex interaction (X² = 86.236, df = 45, p = 0.0002), indicating that the effect of sex on infusions varied by strain. When examining the average infusions during the final two days of cocaine IVSA training, we observed a wide range of infusions, from 0 (CC068) to the maximum of 60 infusions (CC004, CC043, CC001, CC007, CC013, CC015, CC017, CC018, CC028, CC061, and CC080). We estimated heritability for the number of infusions during cocaine IVSA training to be 0.38 (Table 2), indicating a sizable genetic influence.

Exploring the relationship between responding for food pellets or cocaine infusions, when each was presented alone, revealed several distinct patterns across strains (Online Resource 1, Fig. S1c). Most strains responded robustly to both food and cocaine, such as CC061, which received the maximum number of infusions and near-maximum food rewards. In contrast, a subset of strains responded more for cocaine infusions than food pellets, the best example of which is CC080, which received maximum cocaine rewards but approximately 10 food rewards. Two other strains, CC074 and CC025, showed the opposite pattern, obtaining more food rewards than cocaine rewards. The final notable group comprises strains that neither responded for food nor cocaine rewards, for example CC068, with near-zero responding for both reward types.

To illustrate the range of strain behavior, we examined four representative strains across the composite of choice and punishment slopes (Fig. 1a). During food training (Fig. 1c), CC084 acquired quickly and approached the 60-pellet maximum, CC027 peaked early and then declined, CC007 was variable but generally high, and CC037 earned fewer than 10 pellets per session throughout. During cocaine self-administration training (Fig. 1d), CC007 and CC084 earned at or near the 60-infusion maximum in most sessions and CC027 was close behind, whereas CC037 earned few infusions on average.

**Fig. 1.**
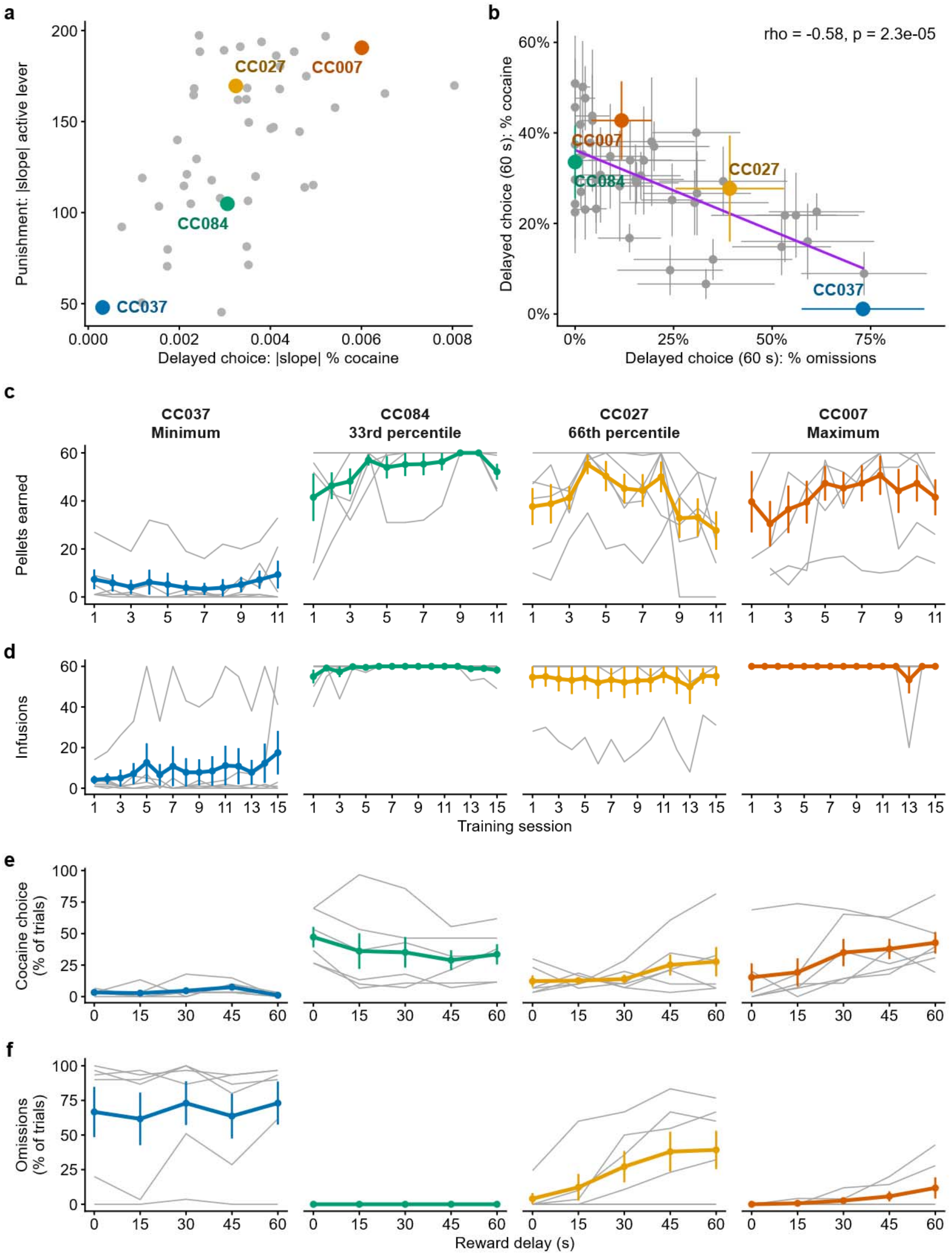
Four representative strains and their strain-dependent variation in cocaine–food choice behavior (a) Mean absolute slope of cocaine choice across reward delays and the mean absolute slope of active lever presses across shock intensities. Representative strains at the minimum (CC037), approximately 33rd percentile (CC084), approximately 66th percentile (CC027), and maximum (CC007) of a composite of the two measures are colored and labeled; all other strains are shown in gray. (b) Relationship between Percent Omissions and Percent Cocaine Choice at the 60-second reward delay. Each point represents a strain mean, and error bars denote SEM. The four selected strains are colored as in (a). A fitted linear regression line illustrates the overall relationship. Strains that respond for drug have low numbers of omissions when reward is delayed, whereas strains that respond preferentially for food tend to omit more trials with a delay. (c–f) Data for the four representative strains, shown as columns ordered from the lowest to the highest composite score. Thin gray lines are individual mice, and bold colored lines are strain means (± SEM). (c) Food pellets earned per food training session. (d) Cocaine infusions earned per cocaine self-administration training session. (e) Percent Cocaine Choice across reward delays. (f) Percent Omissions across reward delays

### Choice

We observed substantial strain-dependent variation in total cocaine choices made during choice sessions. Because palatable food is immediately rewarding but cocaine has a delayed onset following infusion, a delay was imposed to lower the salience of the food reward relative to the cocaine infusion. After accounting for the random effect of subject and the effect of delay in reward delivery following response, strain had a significant influence on cocaine choice behavior (X² = 121.56, df = 46, p = 9.67 x 10^−09^). Delay also significantly affected cocaine choices after controlling for strain and subject (X² = 318.71, df = 1, p < 2.2 x 10□¹□). In addition, the strain x delay interaction was significant (X² = 162.5, df = 46, p = 6.50 x 10□¹□), indicating that the impact of delay on choice behavior varied across strains. Sex did not significantly contribute to cocaine choice behavior after accounting for delay and subject (X² = 1.81, df = 1, p = 0.1786). However, the strain by sex interaction was significant (X² = 89.623, df = 44, p = 5.89 × 10□), indicating that the effect of sex on cocaine choices varied by strain.

A similar pattern emerged for omissions (trials that ended in no selection) during choice sessions. After accounting for the random effect of subject and the effect of delay, strain had a significant effect on omission counts (X² = 190.78, df = 46, p < 2.2 x 10□¹□). Delay also significantly influenced omissions independent of strain (X² = 95.06, df = 1, p < 2.2 x 10□¹□). The strain × delay interaction was likewise significant (X² = 228.44, df = 46, p < 2.2 x 10□¹□), indicating that the impact of delay on omissions varied substantially across strains, yet no significant sex effects in omissions were detected after accounting for delay and subject (X² = 0.52, df = 1, p = 0.47). However, the strain by sex interaction for omissions was also significant (X² = 109.29, df = 44, p = 1.78 x 10□□□), indicating that the effect of sex on omissions likewise varied by strain.

The four representative strains illustrate this variation across delays (Fig. 1e, f). Cocaine choice rose with delay in CC027 and CC007, declined modestly in CC084, and remained near zero in CC037. Omissions were near zero in CC084, rose with delay in CC027, remained low in CC007, and exceeded 60% of trials at every delay in CC037. Together with its low food and cocaine intake during training (Fig. 1c, d), this suggests that the low cocaine choice of CC037 reflects low overall task engagement rather than a clear preference for food.

To further quantify strain differences in choice under delay, we summarized behavior across delays using the area under the curve (AUC) and linear slope for percent cocaine choice and percent omissions (Online Resource 1, Fig. S2b–e). AUC reflects overall response level, whereas slope reflects sensitivity to increasing delay. Percent cocaine choice AUC varied continuously across strains (e.g., low in CC012 and CC037, high in CC032 and CC017), whereas omission AUC was strongly right-skewed, with most strains near zero and a subset (e.g., CC041, CC037) omitting a large share of trials regardless of delay. Cocaine choice slopes were positive in most strains (e.g., CC051, CC079) and near zero or negative in a few (e.g., CC084, CC023), and omission slopes clustered near zero, with positive slopes in some strains (e.g., CC025, CC074) and negative slopes in others (e.g., CC010, CC012). Heritability was modest for cocaine choice AUC (H² = 0.25) and higher for omission AUC (H² = 0.45), and lower for the slope measures (cocaine choice slope H² = 0.14; omission slope H² = 0.20; Table 2), indicating that delay-dependent changes in responding were less strongly genetically determined than overall response levels.

We next examined the relationship between omissions and cocaine choice across strains at the longest delay (60 s; Fig. 1b). Percent omissions were negatively correlated with percent cocaine choice (ρ = −0.58, df = 45, p = 2.3 × 10), indicating that strains with higher omission rates tended to exhibit lower cocaine choice. Some strains (e.g., CC059, CC079) showed approximately equal allocation between cocaine and food choices, whereas high-omission strains (e.g., CC037, CC041) omitted responses on a majority of trials (∼75%) and clustered at the low end of cocaine choice. Overall, strains with the highest levels of cocaine choice had few omissions, whereas strains with the highest levels of food choice had many.

### Punishment

During the punishment testing phase, there was substantial strain-dependent variation in active lever pressing. After accounting for the random effect of subject and the effect of shock intensity, strain had a significant effect on the number of active lever presses (X² = 99.525, df = 46, p = 8.17 × 10□). Shock intensity itself robustly influenced active responding after controlling for strain and subject (X² = 12,999, df = 1, p < 2.2 × 10□¹□). The strain by shock intensity interaction was also significant (X² = 3,622.2, df = 46, p < 2.2 × 10□¹□), indicating that strains differed markedly in how their active responding decreased as shock intensity increased. There was no significant sex difference in active lever responding after accounting for shock intensity and subject (X² = 1.2465, df = 1, p = 0.2642), and the strain by sex interaction was trending (X² = 57.322, df = 43, p = 0.0708). The four representative strains illustrate this variation (Fig. 2b). CC084 maintained maximal responding through 0.1 mA and then declined gradually, still pressing about 25 times per session at 0.35 mA, whereas CC027 and CC007 showed steep suppression by 0.15–0.2 mA, and CC037 responded little at any intensity.

**Fig. 2.**
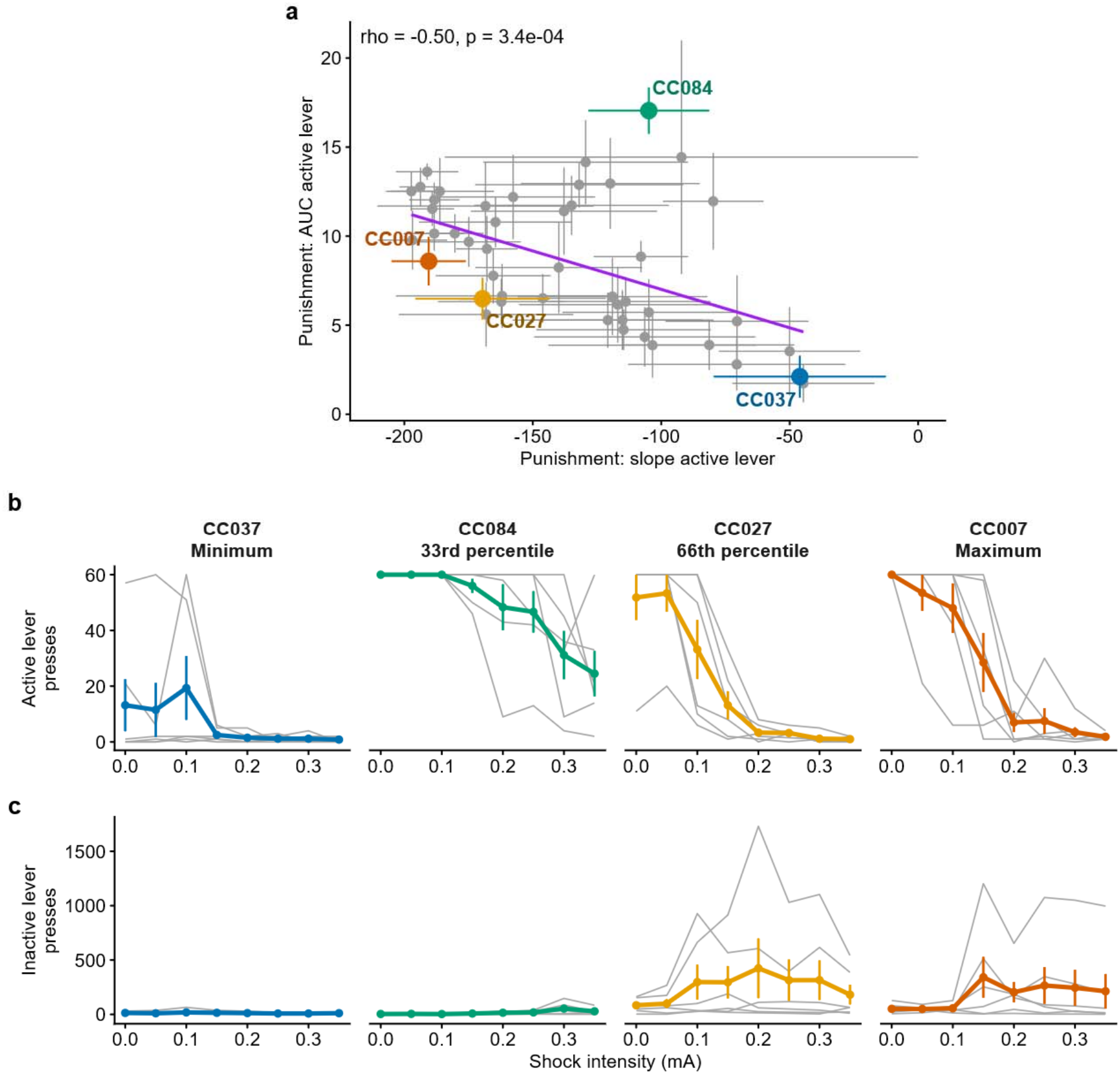
Strain-dependent variation in responding during the shock-punishment procedure (a) Relationship between Punishment Slope (active lever presses) and Punishment AUC (active lever presses) across strains. Each point represents a strain mean, and error bars denote SEM. The four representative strains in Fig. 1 are colored and labeled; all other strains are shown in gray. A fitted linear regression line illustrates the overall relationship, and the Spearman correlation coefficient is displayed. More negative slope values reflect greater punishment sensitivity. (b, c) Data for the four representative strains, shown as columns ordered from the lowest to the highest composite score (as in Fig. 1). Thin gray lines are individual mice, and bold colored lines are strain means (± SEM). (b) Active lever presses at each footshock intensity (0–0.35 mA). (c) Inactive lever presses at each footshock intensity

Strain-dependent variation was also evident in inactive lever responding. After accounting for the random effect of subject and the effect of shock intensity, strain significantly affected the number of inactive lever presses (X² = 125.97, df = 46, p = 2.29 × 10□). Shock intensity strongly influenced inactive lever pressing independent of strain (X² = 14,222, df = 1, p < 2.2 × 10□¹□). The strain by shock intensity interaction was again significant (X² = 4,442.3, df = 46, p < 2.2 × 10□¹□), indicating that strains differed substantially in how their inactive responding changed as shock intensity increased. Sex did not significantly influence inactive lever pressing after controlling for shock intensity and subject (X² = 0.0155, df = 1, p = 0.9011), and there was no significant strain by sex interaction for inactive responding (X² = 53.758, df = 43, p = 0.1259).

Inactive-lever pressing remained near zero in CC037 and CC084 but increased with shock intensity in CC027 and CC007, driven largely by individual mice with very high counts (Fig. 2c).

To characterize punishment sensitivity, we summarized responding across shock intensities using AUC and slope for active- and inactive-lever presses (Online Resource 1, Fig. S3b–e). Active-lever AUC varied continuously across strains: some (e.g., CC025, CC037) showed minimal responding as shock intensity increased, whereas others (e.g., CC084, CC061) maintained responding, indicating greater persistence despite footshock. Active-lever slopes were negative in every strain, confirming that footshock reliably suppressed responding, but the magnitude varied from steep declines (e.g., CC013, CC032) to shallower declines (e.g., CC025, CC037). Inactive-lever AUC and slope were right-skewed, with most strains near zero and a few elevated (e.g., CC002 and CC078 for AUC; CC002 and CC057 for slope), indicating that elevated inactive responding is concentrated in a limited subset of strains. Heritability was substantial for AUC (active H² = 0.41; inactive H² = 0.44) and more modest for slope (active H² = 0.17; inactive H² = 0.21; Table 2), indicating a stronger genetic contribution to overall response level than to the rate of suppression.

We next examined the relationship between slope and AUC of active-lever pressing across strains. The two measures were negatively correlated (ρ = −0.50, df = 45, p = 0.00034; Fig. 2a), indicating that strains with higher overall responding under punishment tended to show steeper reductions in active lever pressing as shock intensity increased. High-AUC strains (e.g., CC080, CC004) clustered at more negative slopes, whereas low-AUC strains (e.g., CC025, CC037) showed comparatively shallow slopes. Because slope magnitude depends on baseline response levels, strains with low overall responding have a more limited range for suppression, so active-lever slope and AUC are most appropriately interpreted together when assessing footshock sensitivity. This combined interpretation identifies high-responding, punishment-resistant strains (e.g., CC084, CC060).

### Correlation and PCA

We examined the relationship between cocaine choice and punishment sensitivity. Drug preference (delayed cocaine choice AUC) was positively correlated with active lever pressing during the punishment phase (AUC across increasing shock intensities; Fig. 3a; ρ = 0.489, df = 45, p = 0.000485), indicating that strains with greater cocaine choice tended to maintain higher levels of cocaine seeking despite punishment. Inspection of strain-level patterns showed that high cocaine-choice strains had higher punishment AUC values, whereas strains with low cocaine choice had lower levels of active lever pressing with punishment. In contrast, the AUC of omissions during the choice phase showed a trend toward a positive association with the slope of active lever pressing with increasing shock intensity during the punishment phase (Fig. 3b; ρ = 0.373, df = 45, p = 0.00987; p_adj = 0.062). Strains with high omission AUC during the choice phase clustered at shallower (less negative) active slopes during the punishment phase, whereas low-omission strains were more broadly distributed across steeper punishment slopes.

**Fig. 3.**
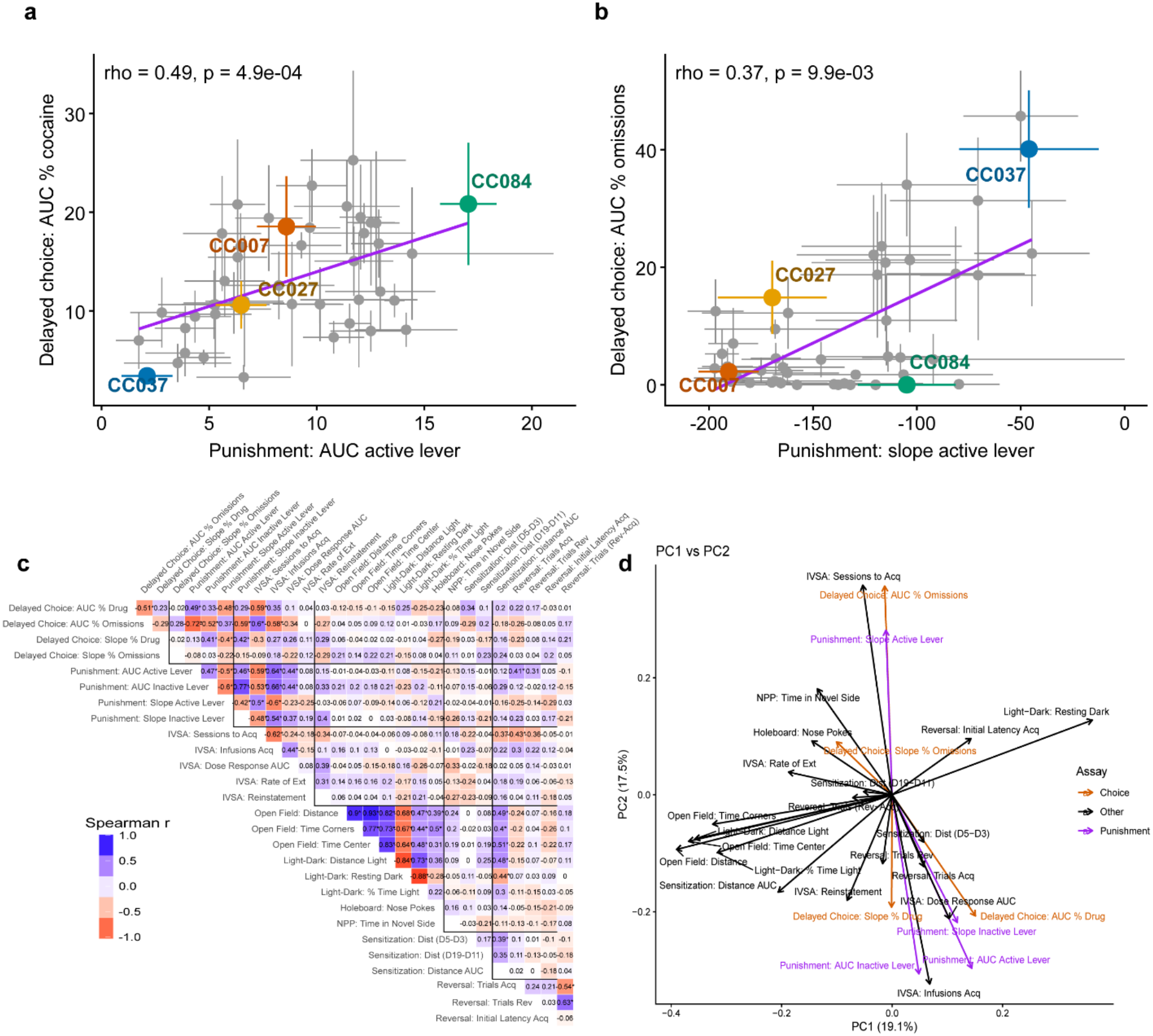
Relationships among cocaine–food choice and punishment sensitivity traits across strains (a) Relationship between Punishment AUC (active lever presses) and Percent Cocaine Choice AUC. Each point represents a strain mean, and error bars denote SEM. The four representative strains in Fig. 1 are colored and labeled; all other strains are shown in gray. A fitted linear regression line is overlaid, and the Spearman correlation coefficient is displayed. (b) Relationship between Punishment Slope (active lever presses) and Percent Omissions AUC, shown as in (a). More negative slope values reflect greater punishment sensitivity. (c) Pairwise Spearman correlation matrix across all behavioral traits. Tile color reflects correlation strength and direction (blue = positive, red = negative), and values within each tile show Spearman’s r. Asterisks denote correlations that remain significant after multiple-comparison correction (adjusted p < 0.05). Only the upper triangle of the matrix is shown. (d) Principal component analysis (PCA) loadings plot of behavioral traits. Arrows represent trait loadings onto PC1 and PC2, with arrow length indicating contribution strength. Traits are colored by assay (Choice, Punishment, Other). Axes indicate the percentage of variance explained by each principal component

Next, we examined choice and punishment measures related to previously published data on cocaine self-administration in the same strains (Fig. 3c; Dickson et al. 2025). Greater cocaine choice was correlated with faster acquisition of IVSA behavior (fewer sessions to acquisition; ρ = −0.59, df = 44, p_adj = 0.0003) and tended to be associated with increased cocaine intake (infusions during acquisition; ρ = 0.35, df = 44, p_adj = 0.0999), whereas the number of omissions during choice showed the inverse relationships (ρ = 0.60, df = 44, p_adj = 0.0002 and ρ = −0.58, df = 44, p_adj = 0.0003, respectively). Together, these findings indicate that strains with increased cocaine choice relative to food have faster acquisition of cocaine self-administration and a trend toward higher levels of intake, while strains with more omissions in the choice phase reflect reduced engagement with cocaine. In addition, a notable association was observed for another drug-related measure, with punishment active lever AUC showing the strongest correlation with infusions during acquisition (ρ = 0.64, df = 44, p_adj = 3.58 × 10^−5^). The full set of pairwise Spearman correlations is shown in Fig. 3c, with correlations that remain significant after multiple-comparison correction marked by asterisks (see also Table 4).

**Table 4.**
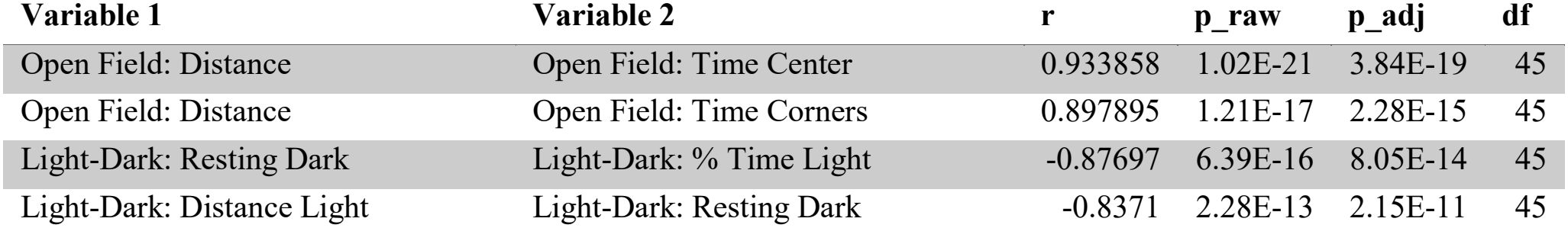
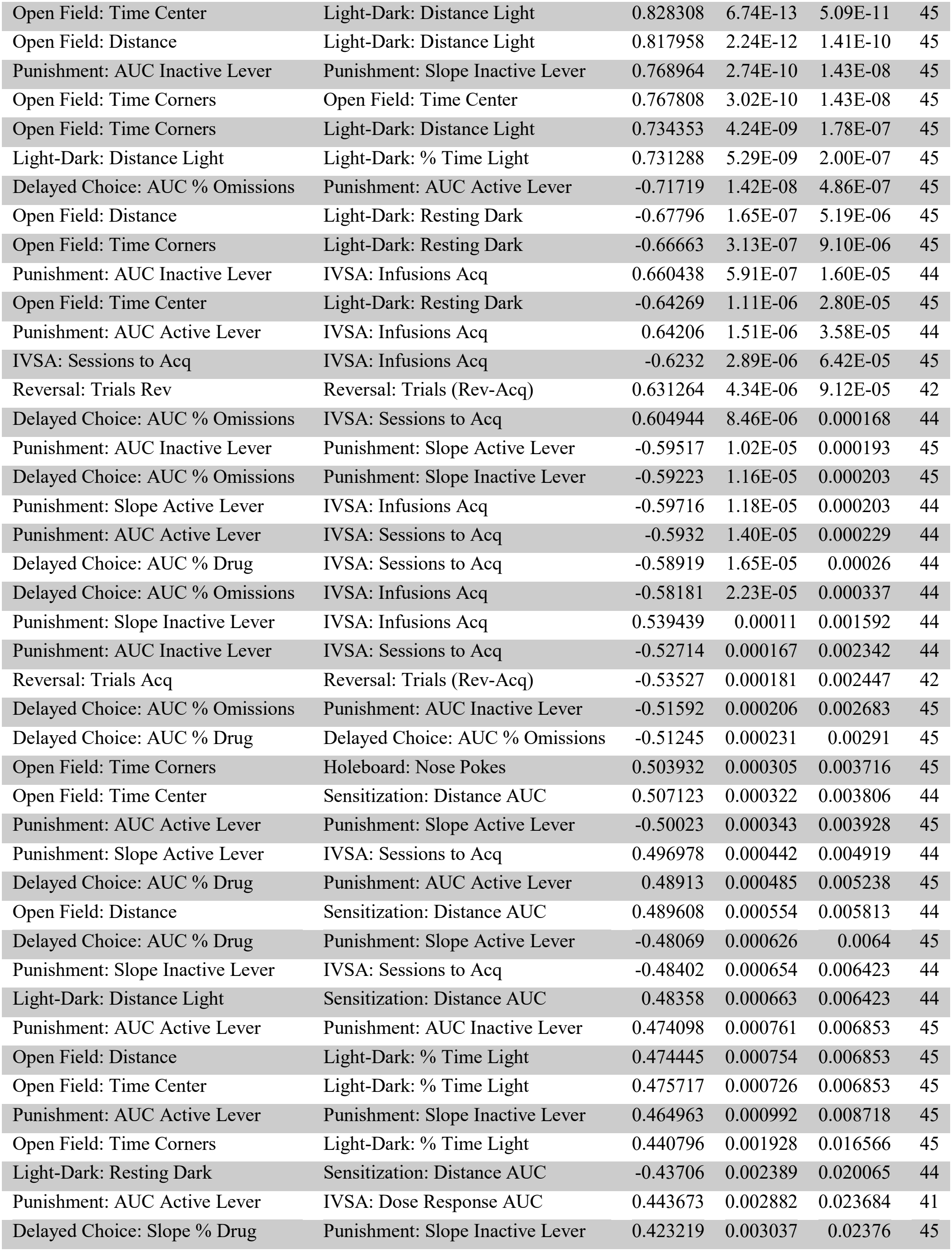
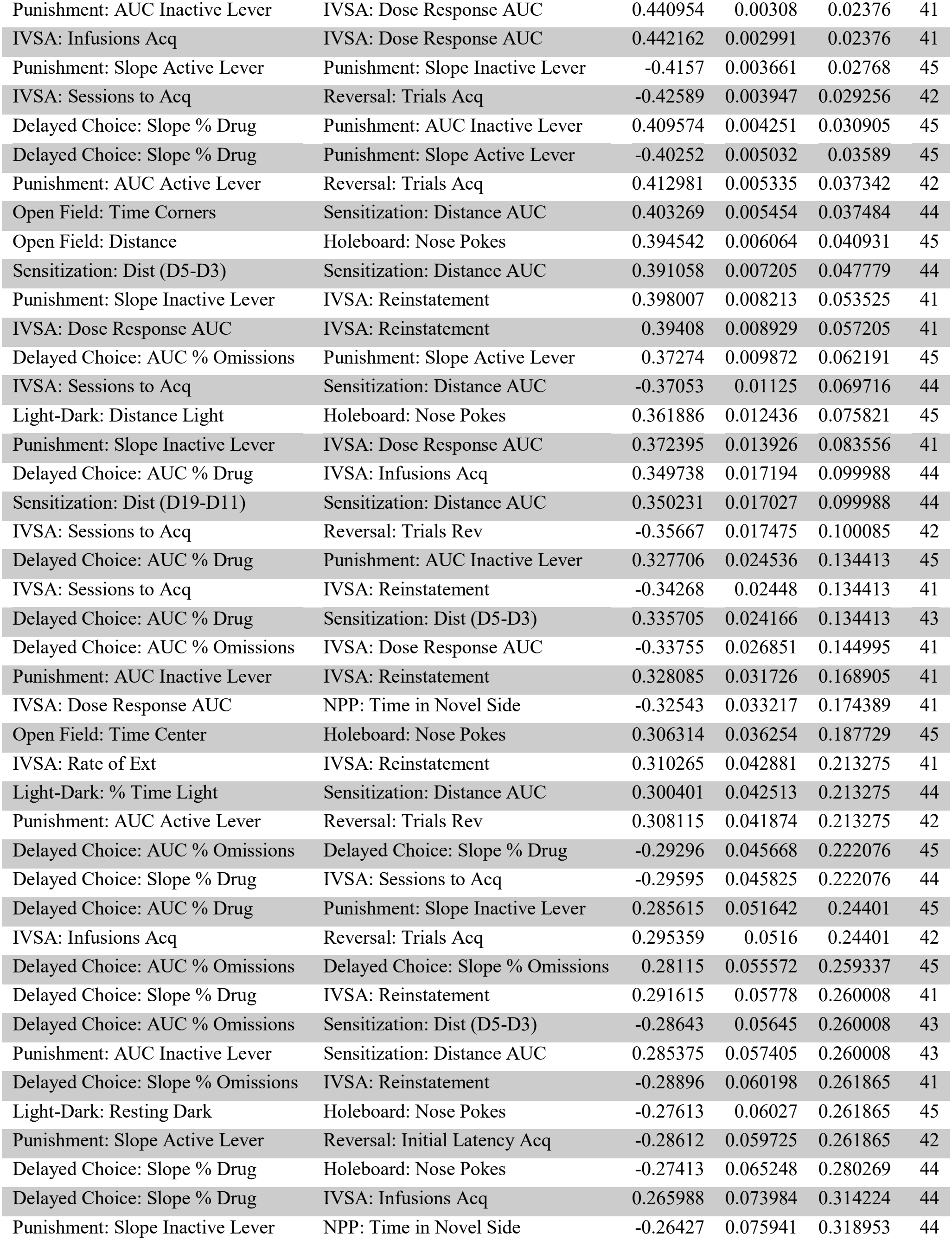
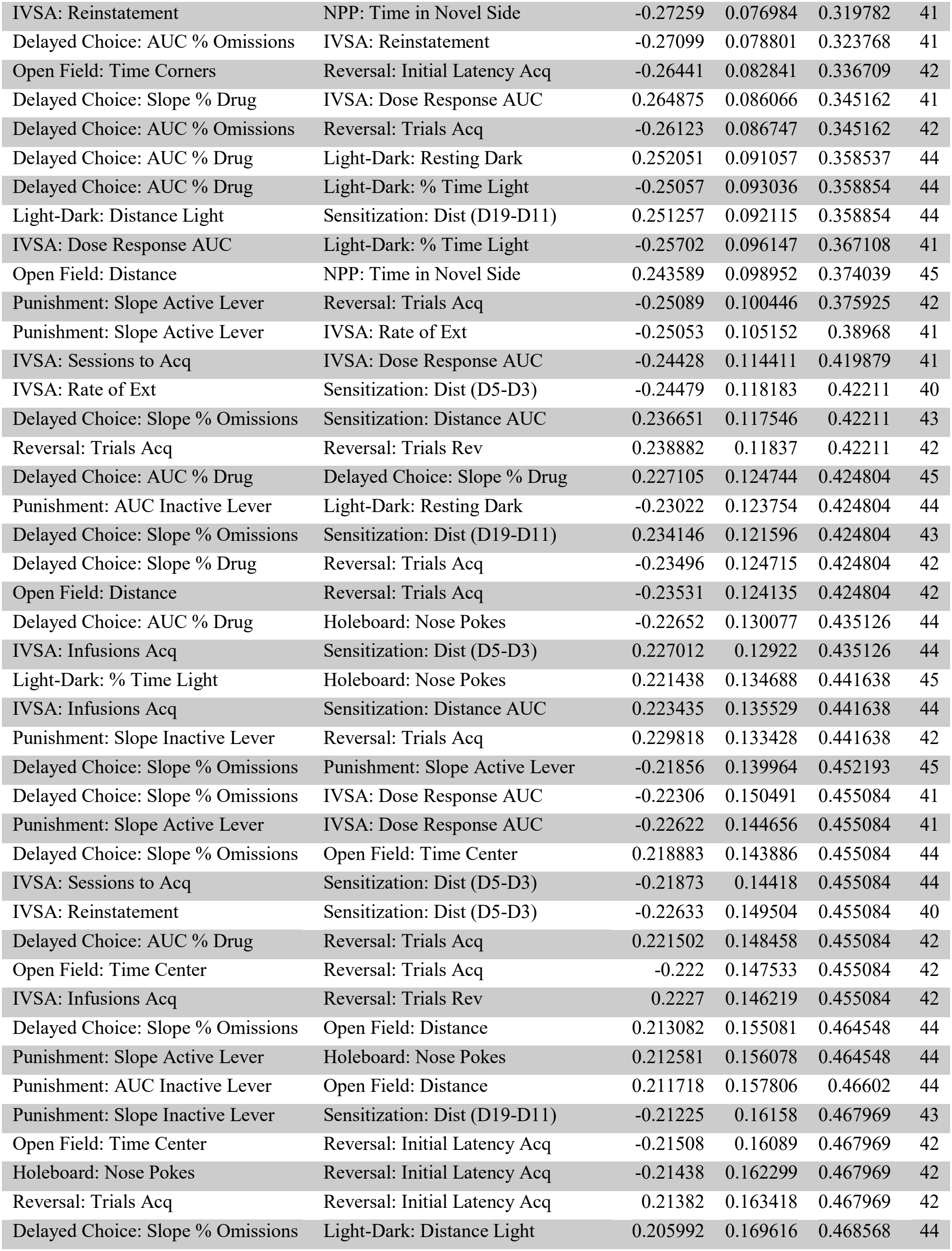
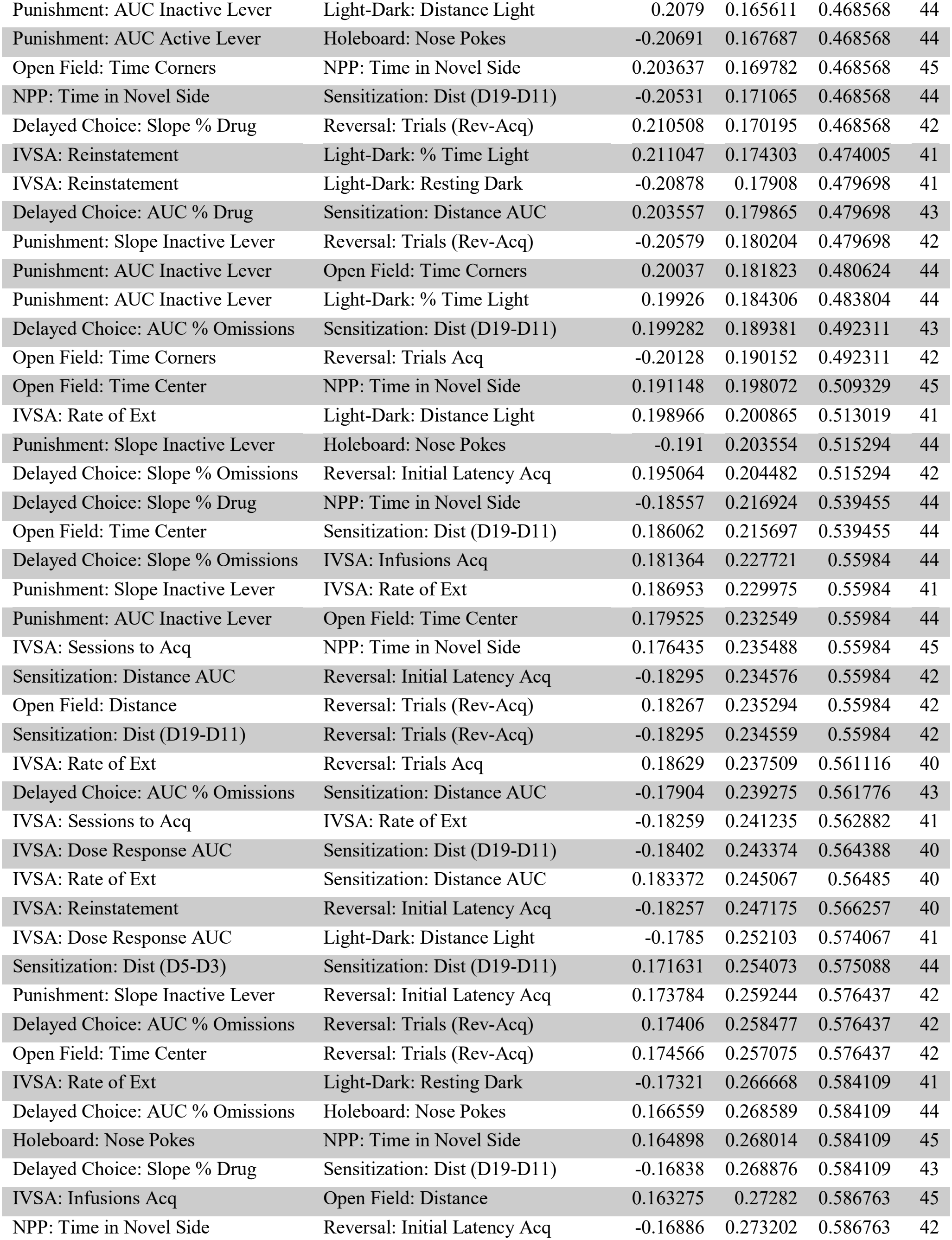
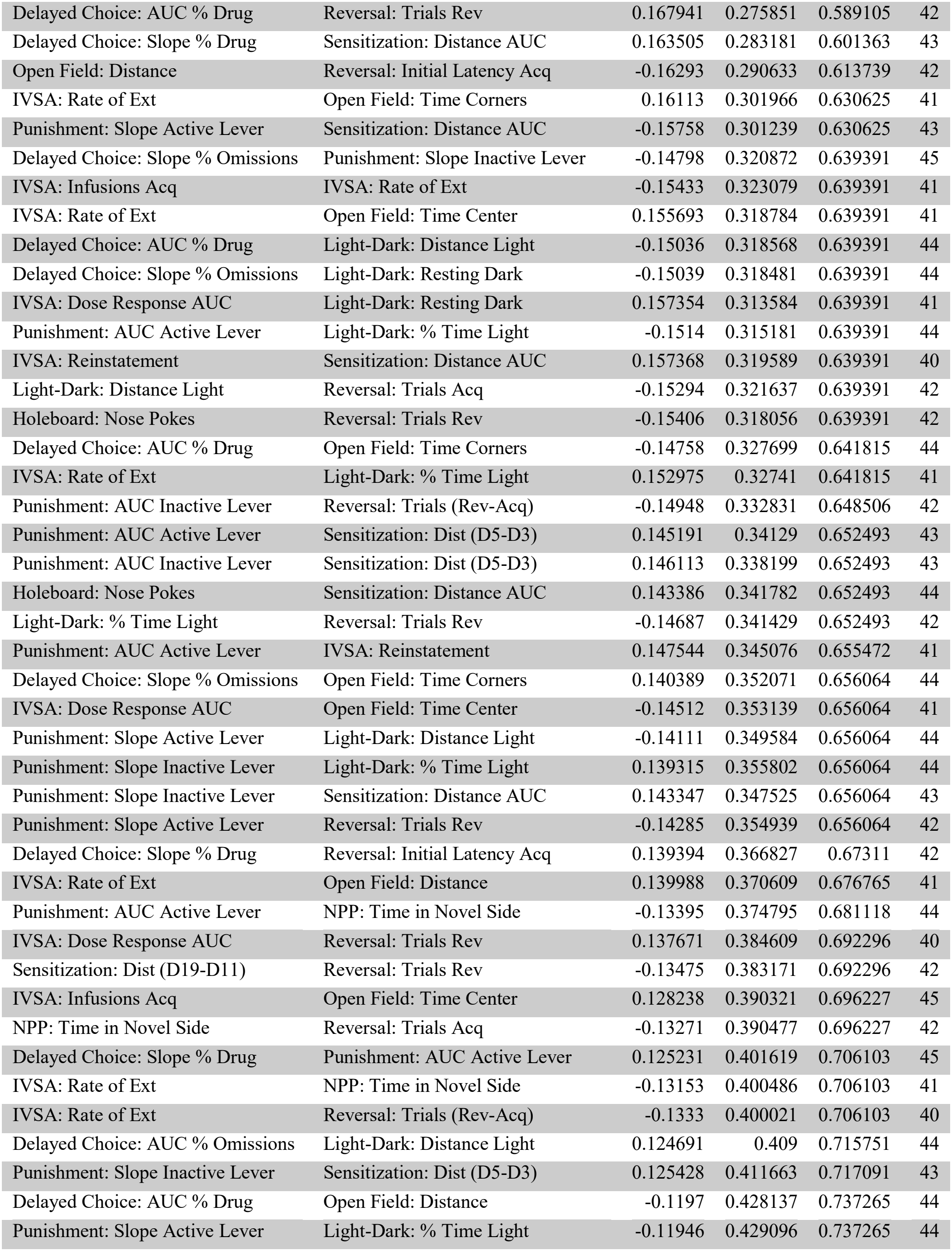
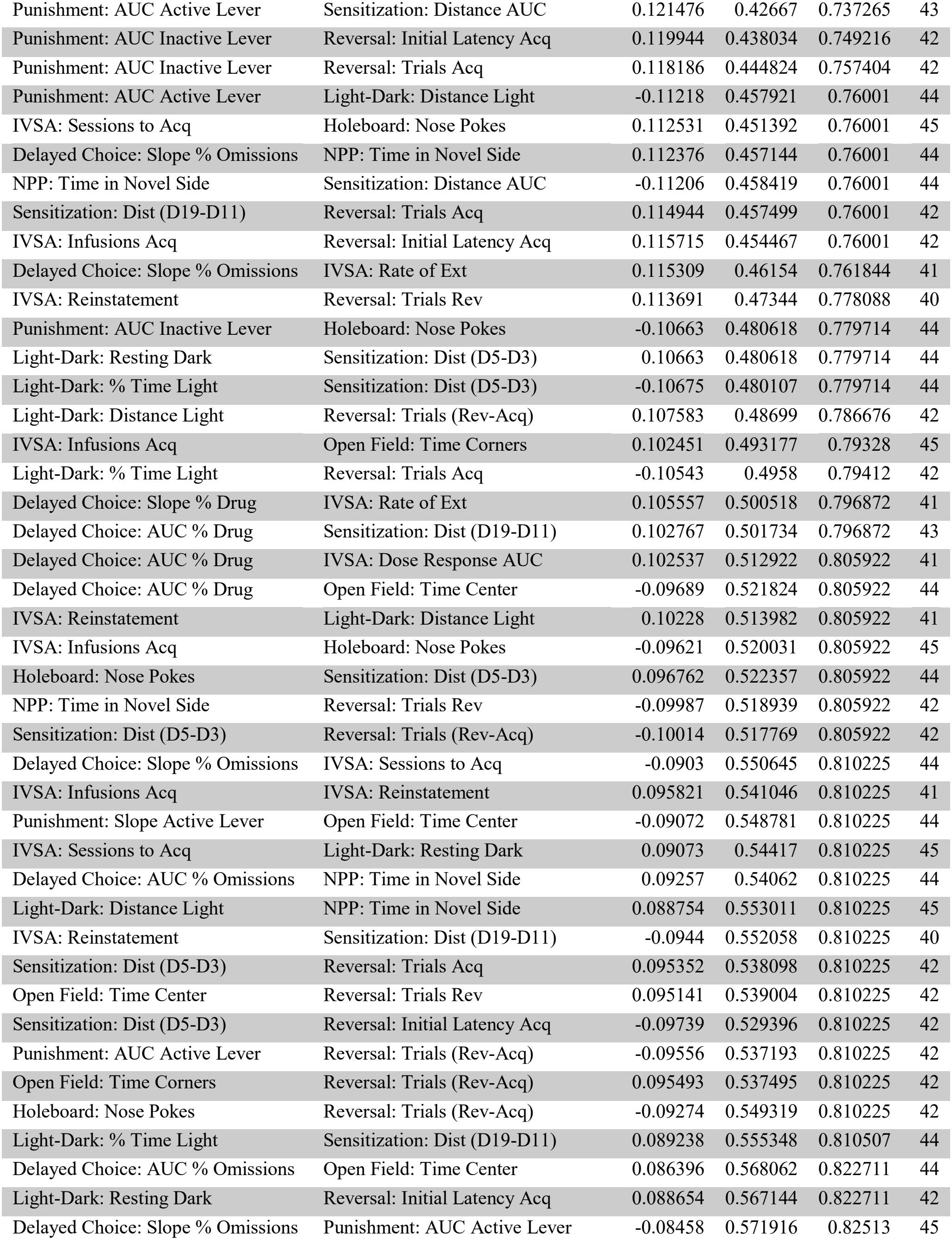
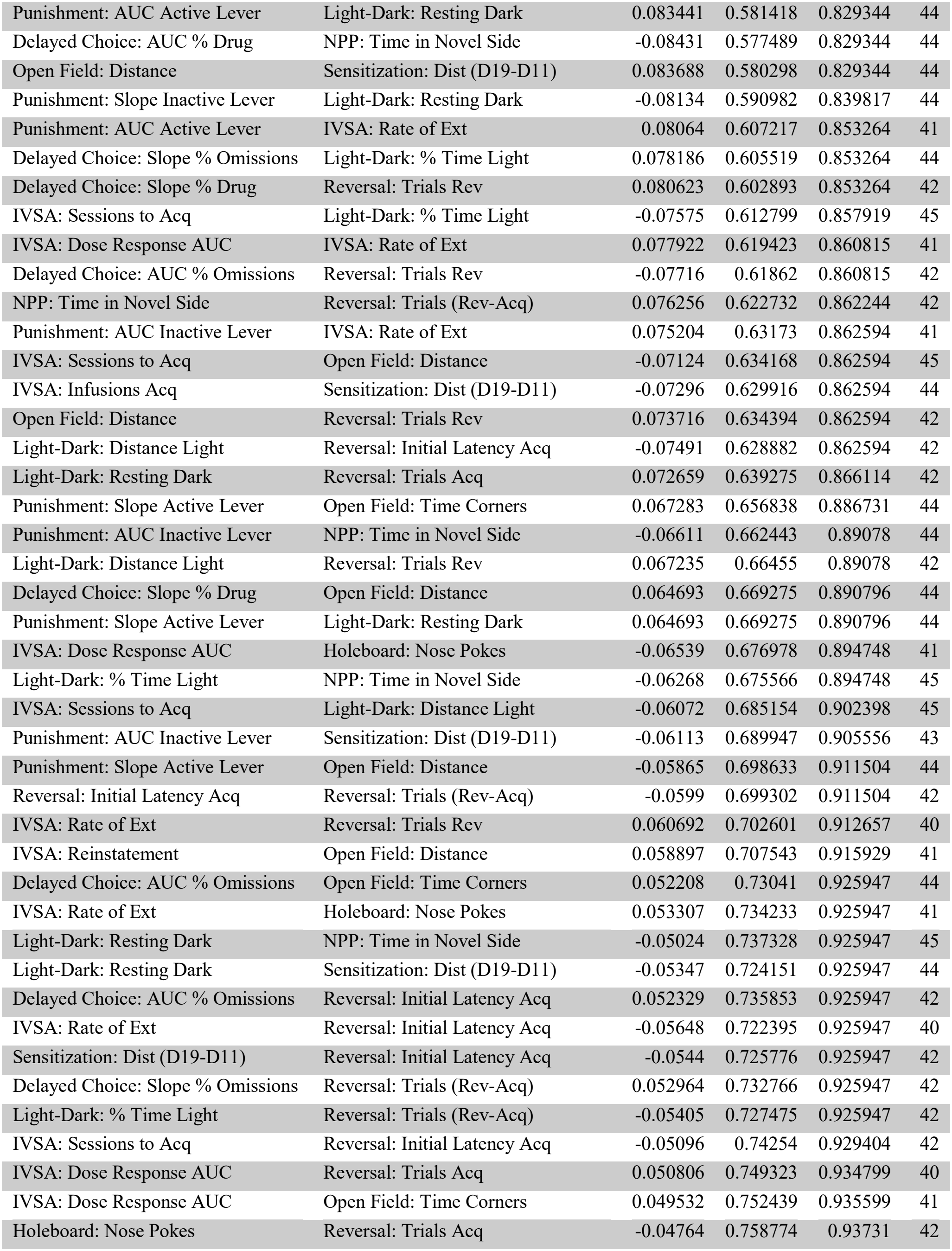
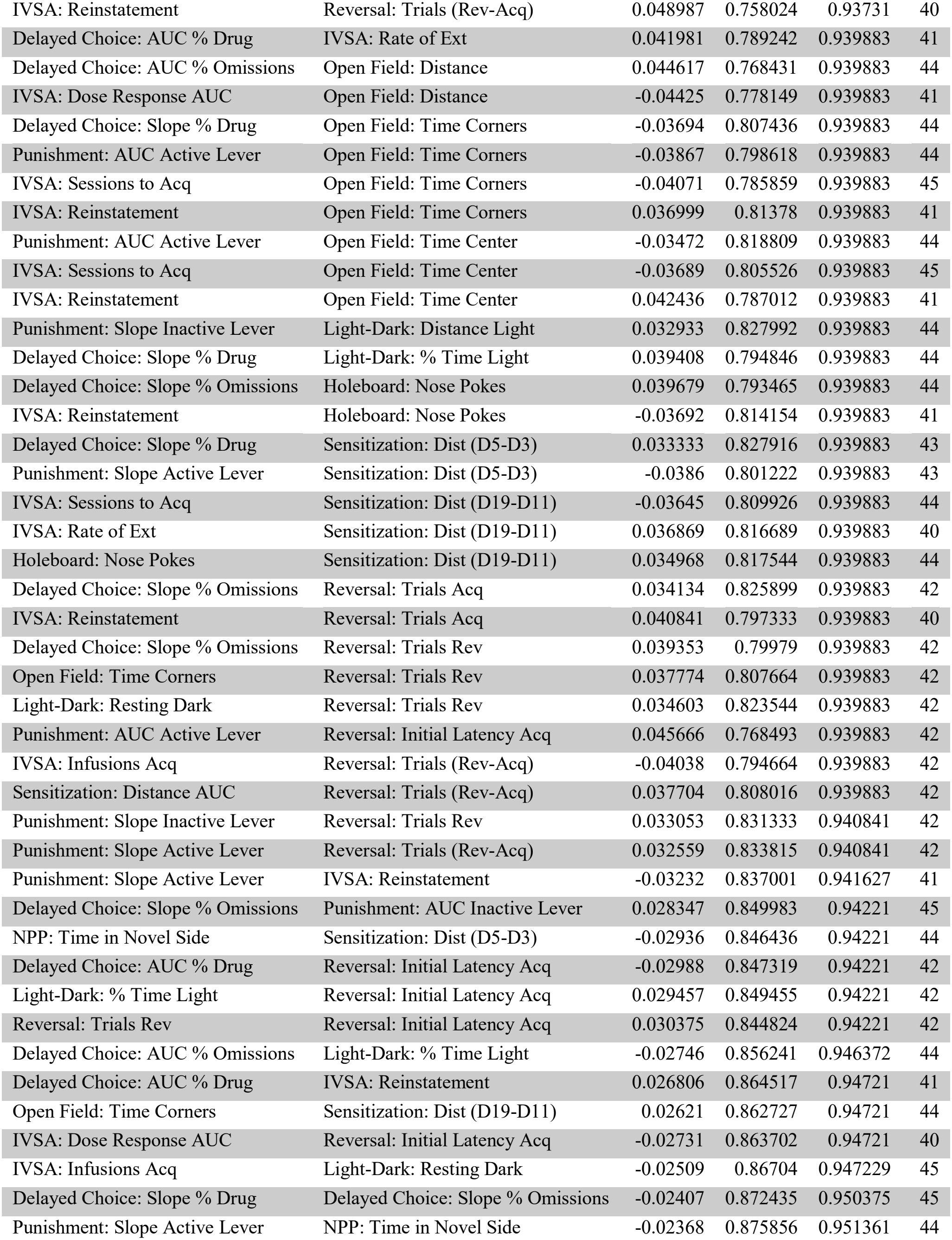
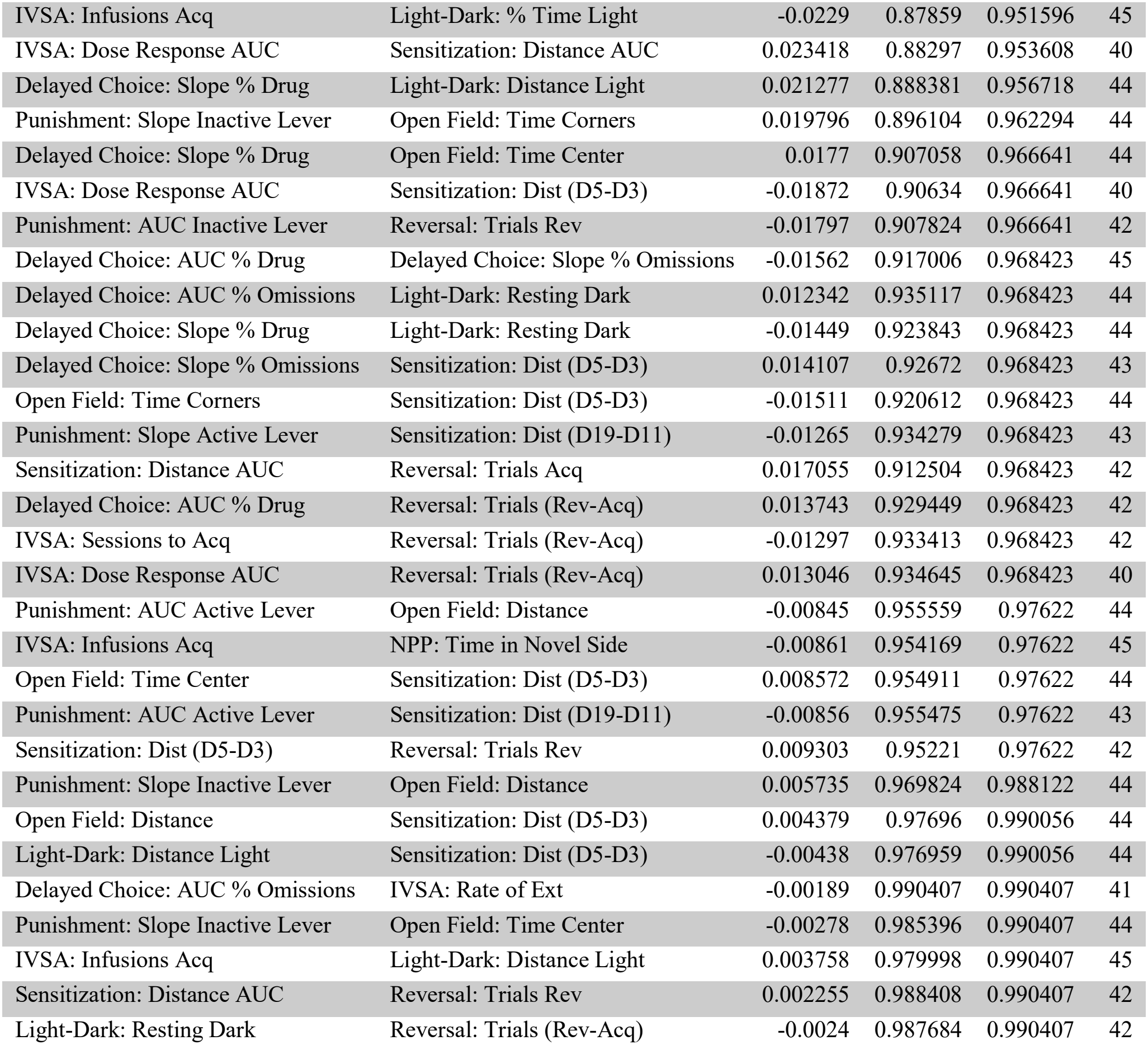

| **Variable 1** | **Variable 2** | **r** | **p_raw** | **p_adj** | **df** |
|---|---|---|---|---|---|
| Open Field: Distance | Open Field: Time Center | 0.933858 | 1.02E-21 | 3.84E-19 | 45 |
| Open Field: Distance | Open Field: Time Corners | 0.897895 | 1.21E-17 | 2.28E-15 | 45 |
| Light-Dark: Resting Dark | Light-Dark: % Time Light | -0.87697 | 6.39E-16 | 8.05E-14 | 45 |
| Light-Dark: Distance Light | Light-Dark: Resting Dark | -0.8371 | 2.28E-13 | 2.15E-11 | 45 |
| Open Field: Time Center | Light-Dark: Distance Light | 0.828308 | 6.74E-13 | 5.09E-11 | 45 |
| Open Field: Distance | Light-Dark: Distance Light | 0.817958 | 2.24E-12 | 1.41E-10 | 45 |
| Punishment: AUC Inactive Lever | Punishment: Slope Inactive Lever | 0.768964 | 2.74E-10 | 1.43E-08 | 45 |
| Open Field: Time Corners | Open Field: Time Center | 0.767808 | 3.02E-10 | 1.43E-08 | 45 |
| Open Field: Time Corners | Light-Dark: Distance Light | 0.734353 | 4.24E-09 | 1.78E-07 | 45 |
| Light-Dark: Distance Light | Light-Dark: % Time Light | 0.731288 | 5.29E-09 | 2.00E-07 | 45 |
| Delayed Choice: AUC % Omissions | Punishment: AUC Active Lever | -0.71719 | 1.42E-08 | 4.86E-07 | 45 |
| Open Field: Distance | Light-Dark: Resting Dark | -0.67796 | 1.65E-07 | 5.19E-06 | 45 |
| Open Field: Time Corners | Light-Dark: Resting Dark | -0.66663 | 3.13E-07 | 9.10E-06 | 45 |
| Punishment: AUC Inactive Lever | IVSA: Infusions Acq | 0.660438 | 5.91E-07 | 1.60E-05 | 44 |
| Open Field: Time Center | Light-Dark: Resting Dark | -0.64269 | 1.11E-06 | 2.80E-05 | 45 |
| Punishment: AUC Active Lever | IVSA: Infusions Acq | 0.64206 | 1.51E-06 | 3.58E-05 | 44 |
| IVSA: Sessions to Acq | IVSA: Infusions Acq | -0.6232 | 2.89E-06 | 6.42E-05 | 45 |
| Reversal: Trials Rev | Reversal: Trials (Rev-Acq) | 0.631264 | 4.34E-06 | 9.12E-05 | 42 |
| Delayed Choice: AUC % Omissions | IVSA: Sessions to Acq | 0.604944 | 8.46E-06 | 0.000168 | 44 |
| Punishment: AUC Inactive Lever | Punishment: Slope Active Lever | -0.59517 | 1.02E-05 | 0.000193 | 45 |
| Delayed Choice: AUC % Omissions | Punishment: Slope Inactive Lever | -0.59223 | 1.16E-05 | 0.000203 | 45 |
| Punishment: Slope Active Lever | IVSA: Infusions Acq | -0.59716 | 1.18E-05 | 0.000203 | 44 |
| Punishment: AUC Active Lever | IVSA: Sessions to Acq | -0.5932 | 1.40E-05 | 0.000229 | 44 |
| Delayed Choice: AUC % Drug | IVSA: Sessions to Acq | -0.58919 | 1.65E-05 | 0.00026 | 44 |
| Delayed Choice: AUC % Omissions | IVSA: Infusions Acq | -0.58181 | 2.23E-05 | 0.000337 | 44 |
| Punishment: Slope Inactive Lever | IVSA: Infusions Acq | 0.539439 | 0.00011 | 0.001592 | 44 |
| Punishment: AUC Inactive Lever | IVSA: Sessions to Acq | -0.52714 | 0.000167 | 0.002342 | 44 |
| Reversal: Trials Acq | Reversal: Trials (Rev-Acq) | -0.53527 | 0.000181 | 0.002447 | 42 |
| Delayed Choice: AUC % Omissions | Punishment: AUC Inactive Lever | -0.51592 | 0.000206 | 0.002683 | 45 |
| Delayed Choice: AUC % Drug | Delayed Choice: AUC % Omissions | -0.51245 | 0.000231 | 0.00291 | 45 |
| Open Field: Time Corners | Holeboard: Nose Pokes | 0.503932 | 0.000305 | 0.003716 | 45 |
| Open Field: Time Center | Sensitization: Distance AUC | 0.507123 | 0.000322 | 0.003806 | 44 |
| Punishment: AUC Active Lever | Punishment: Slope Active Lever | -0.50023 | 0.000343 | 0.003928 | 45 |
| Punishment: Slope Active Lever | IVSA: Sessions to Acq | 0.496978 | 0.000442 | 0.004919 | 44 |
| Delayed Choice: AUC % Drug | Punishment: AUC Active Lever | 0.48913 | 0.000485 | 0.005238 | 45 |
| Open Field: Distance | Sensitization: Distance AUC | 0.489608 | 0.000554 | 0.005813 | 44 |
| Delayed Choice: AUC % Drug | Punishment: Slope Active Lever | -0.48069 | 0.000626 | 0.0064 | 45 |
| Punishment: Slope Inactive Lever | IVSA: Sessions to Acq | -0.48402 | 0.000654 | 0.006423 | 44 |
| Light-Dark: Distance Light | Sensitization: Distance AUC | 0.48358 | 0.000663 | 0.006423 | 44 |
| Punishment: AUC Active Lever | Punishment: AUC Inactive Lever | 0.474098 | 0.000761 | 0.006853 | 45 |
| Open Field: Distance | Light-Dark: % Time Light | 0.474445 | 0.000754 | 0.006853 | 45 |
| Open Field: Time Center | Light-Dark: % Time Light | 0.475717 | 0.000726 | 0.006853 | 45 |
| Punishment: AUC Active Lever | Punishment: Slope Inactive Lever | 0.464963 | 0.000992 | 0.008718 | 45 |
| Open Field: Time Corners | Light-Dark: % Time Light | 0.440796 | 0.001928 | 0.016566 | 45 |
| Light-Dark: Resting Dark | Sensitization: Distance AUC | -0.43706 | 0.002389 | 0.020065 | 44 |
| Punishment: AUC Active Lever | IVSA: Dose Response AUC | 0.443673 | 0.002882 | 0.023684 | 41 |
| Delayed Choice: Slope % Drug | Punishment: Slope Inactive Lever | 0.423219 | 0.003037 | 0.02376 | 45 |
| Punishment: AUC Inactive Lever | IVSA: Dose Response AUC | 0.440954 | 0.00308 | 0.02376 | 41 |
| IVSA: Infusions Acq | IVSA: Dose Response AUC | 0.442162 | 0.002991 | 0.02376 | 41 |
| Punishment: Slope Active Lever | Punishment: Slope Inactive Lever | -0.4157 | 0.003661 | 0.02768 | 45 |
| IVSA: Sessions to Acq | Reversal: Trials Acq | -0.42589 | 0.003947 | 0.029256 | 42 |
| Delayed Choice: Slope % Drug | Punishment: AUC Inactive Lever | 0.409574 | 0.004251 | 0.030905 | 45 |
| Delayed Choice: Slope % Drug | Punishment: Slope Active Lever | -0.40252 | 0.005032 | 0.03589 | 45 |
| Punishment: AUC Active Lever | Reversal: Trials Acq | 0.412981 | 0.005335 | 0.037342 | 42 |
| Open Field: Time Corners | Sensitization: Distance AUC | 0.403269 | 0.005454 | 0.037484 | 44 |
| Open Field: Distance | Holeboard: Nose Pokes | 0.394542 | 0.006064 | 0.040931 | 45 |
| Sensitization: Dist (D5-D3) | Sensitization: Distance AUC | 0.391058 | 0.007205 | 0.047779 | 44 |
| Punishment: Slope Inactive Lever | IVSA: Reinstatement | 0.398007 | 0.008213 | 0.053525 | 41 |
| IVSA: Dose Response AUC | IVSA: Reinstatement | 0.39408 | 0.008929 | 0.057205 | 41 |
| Delayed Choice: AUC % Omissions | Punishment: Slope Active Lever | 0.37274 | 0.009872 | 0.062191 | 45 |
| IVSA: Sessions to Acq | Sensitization: Distance AUC | -0.37053 | 0.01125 | 0.069716 | 44 |
| Light-Dark: Distance Light | Holeboard: Nose Pokes | 0.361886 | 0.012436 | 0.075821 | 45 |
| Punishment: Slope Inactive Lever | IVSA: Dose Response AUC | 0.372395 | 0.013926 | 0.083556 | 41 |
| Delayed Choice: AUC % Drug | IVSA: Infusions Acq | 0.349738 | 0.017194 | 0.099988 | 44 |
| Sensitization: Dist (D19-D11) | Sensitization: Distance AUC | 0.350231 | 0.017027 | 0.099988 | 44 |
| IVSA: Sessions to Acq | Reversal: Trials Rev | -0.35667 | 0.017475 | 0.100085 | 42 |
| Delayed Choice: AUC % Drug | Punishment: AUC Inactive Lever | 0.327706 | 0.024536 | 0.134413 | 45 |
| IVSA: Sessions to Acq | IVSA: Reinstatement | -0.34268 | 0.02448 | 0.134413 | 41 |
| Delayed Choice: AUC % Drug | Sensitization: Dist (D5-D3) | 0.335705 | 0.024166 | 0.134413 | 43 |
| Delayed Choice: AUC % Omissions | IVSA: Dose Response AUC | -0.33755 | 0.026851 | 0.144995 | 41 |
| Punishment: AUC Inactive Lever | IVSA: Reinstatement | 0.328085 | 0.031726 | 0.168905 | 41 |
| IVSA: Dose Response AUC | NPP: Time in Novel Side | -0.32543 | 0.033217 | 0.174389 | 41 |
| Open Field: Time Center | Holeboard: Nose Pokes | 0.306314 | 0.036254 | 0.187729 | 45 |
| IVSA: Rate of Ext | IVSA: Reinstatement | 0.310265 | 0.042881 | 0.213275 | 41 |
| Light-Dark: % Time Light | Sensitization: Distance AUC | 0.300401 | 0.042513 | 0.213275 | 44 |
| Punishment: AUC Active Lever | Reversal: Trials Rev | 0.308115 | 0.041874 | 0.213275 | 42 |
| Delayed Choice: AUC % Omissions | Delayed Choice: Slope % Drug | -0.29296 | 0.045668 | 0.222076 | 45 |
| Delayed Choice: Slope % Drug | IVSA: Sessions to Acq | -0.29595 | 0.045825 | 0.222076 | 44 |
| Delayed Choice: AUC % Drug | Punishment: Slope Inactive Lever | 0.285615 | 0.051642 | 0.24401 | 45 |
| IVSA: Infusions Acq | Reversal: Trials Acq | 0.295359 | 0.0516 | 0.24401 | 42 |
| Delayed Choice: AUC % Omissions | Delayed Choice: Slope % Omissions | 0.28115 | 0.055572 | 0.259337 | 45 |
| Delayed Choice: Slope % Drug | IVSA: Reinstatement | 0.291615 | 0.05778 | 0.260008 | 41 |
| Delayed Choice: AUC % Omissions | Sensitization: Dist (D5-D3) | -0.28643 | 0.05645 | 0.260008 | 43 |
| Punishment: AUC Inactive Lever | Sensitization: Distance AUC | 0.285375 | 0.057405 | 0.260008 | 43 |
| Delayed Choice: Slope % Omissions | IVSA: Reinstatement | -0.28896 | 0.060198 | 0.261865 | 41 |
| Light-Dark: Resting Dark | Holeboard: Nose Pokes | -0.27613 | 0.06027 | 0.261865 | 45 |
| Punishment: Slope Active Lever | Reversal: Initial Latency Acq | -0.28612 | 0.059725 | 0.261865 | 42 |
| Delayed Choice: Slope % Drug | Holeboard: Nose Pokes | -0.27413 | 0.065248 | 0.280269 | 44 |
| Delayed Choice: Slope % Drug | IVSA: Infusions Acq | 0.265988 | 0.073984 | 0.314224 | 44 |
| Punishment: Slope Inactive Lever | NPP: Time in Novel Side | -0.26427 | 0.075941 | 0.318953 | 44 |
| IVSA: Reinstatement | NPP: Time in Novel Side | -0.27259 | 0.076984 | 0.319782 | 41 |
| Delayed Choice: AUC % Omissions | IVSA: Reinstatement | -0.27099 | 0.078801 | 0.323768 | 41 |
| Open Field: Time Corners | Reversal: Initial Latency Acq | -0.26441 | 0.082841 | 0.336709 | 42 |
| Delayed Choice: Slope % Drug | IVSA: Dose Response AUC | 0.264875 | 0.086066 | 0.345162 | 41 |
| Delayed Choice: AUC % Omissions | Reversal: Trials Acq | -0.26123 | 0.086747 | 0.345162 | 42 |
| Delayed Choice: AUC % Drug | Light-Dark: Resting Dark | 0.252051 | 0.091057 | 0.358537 | 44 |
| Delayed Choice: AUC % Drug | Light-Dark: % Time Light | -0.25057 | 0.093036 | 0.358854 | 44 |
| Light-Dark: Distance Light | Sensitization: Dist (D19-D11) | 0.251257 | 0.092115 | 0.358854 | 44 |
| IVSA: Dose Response AUC | Light-Dark: % Time Light | -0.25702 | 0.096147 | 0.367108 | 41 |
| Open Field: Distance | NPP: Time in Novel Side | 0.243589 | 0.098952 | 0.374039 | 45 |
| Punishment: Slope Active Lever | Reversal: Trials Acq | -0.25089 | 0.100446 | 0.375925 | 42 |
| Punishment: Slope Active Lever | IVSA: Rate of Ext | -0.25053 | 0.105152 | 0.38968 | 41 |
| IVSA: Sessions to Acq | IVSA: Dose Response AUC | -0.24428 | 0.114411 | 0.419879 | 41 |
| IVSA: Rate of Ext | Sensitization: Dist (D5-D3) | -0.24479 | 0.118183 | 0.42211 | 40 |
| Delayed Choice: Slope % Omissions | Sensitization: Distance AUC | 0.236651 | 0.117546 | 0.42211 | 43 |
| Reversal: Trials Acq | Reversal: Trials Rev | 0.238882 | 0.11837 | 0.42211 | 42 |
| Delayed Choice: AUC % Drug | Delayed Choice: Slope % Drug | 0.227105 | 0.124744 | 0.424804 | 45 |
| Punishment: AUC Inactive Lever | Light-Dark: Resting Dark | -0.23022 | 0.123754 | 0.424804 | 44 |
| Delayed Choice: Slope % Omissions | Sensitization: Dist (D19-D11) | 0.234146 | 0.121596 | 0.424804 | 43 |
| Delayed Choice: Slope % Drug | Reversal: Trials Acq | -0.23496 | 0.124715 | 0.424804 | 42 |
| Open Field: Distance | Reversal: Trials Acq | -0.23531 | 0.124135 | 0.424804 | 42 |
| Delayed Choice: AUC % Drug | Holeboard: Nose Pokes | -0.22652 | 0.130077 | 0.435126 | 44 |
| IVSA: Infusions Acq | Sensitization: Dist (D5-D3) | 0.227012 | 0.12922 | 0.435126 | 44 |
| Light-Dark: % Time Light | Holeboard: Nose Pokes | 0.221438 | 0.134688 | 0.441638 | 45 |
| IVSA: Infusions Acq | Sensitization: Distance AUC | 0.223435 | 0.135529 | 0.441638 | 44 |
| Punishment: Slope Inactive Lever | Reversal: Trials Acq | 0.229818 | 0.133428 | 0.441638 | 42 |
| Delayed Choice: Slope % Omissions | Punishment: Slope Active Lever | -0.21856 | 0.139964 | 0.452193 | 45 |
| Delayed Choice: Slope % Omissions | IVSA: Dose Response AUC | -0.22306 | 0.150491 | 0.455084 | 41 |
| Punishment: Slope Active Lever | IVSA: Dose Response AUC | -0.22622 | 0.144656 | 0.455084 | 41 |
| Delayed Choice: Slope % Omissions | Open Field: Time Center | 0.218883 | 0.143886 | 0.455084 | 44 |
| IVSA: Sessions to Acq | Sensitization: Dist (D5-D3) | -0.21873 | 0.14418 | 0.455084 | 44 |
| IVSA: Reinstatement | Sensitization: Dist (D5-D3) | -0.22633 | 0.149504 | 0.455084 | 40 |
| Delayed Choice: AUC % Drug | Reversal: Trials Acq | 0.221502 | 0.148458 | 0.455084 | 42 |
| Open Field: Time Center | Reversal: Trials Acq | -0.222 | 0.147533 | 0.455084 | 42 |
| IVSA: Infusions Acq | Reversal: Trials Rev | 0.2227 | 0.146219 | 0.455084 | 42 |
| Delayed Choice: Slope % Omissions | Open Field: Distance | 0.213082 | 0.155081 | 0.464548 | 44 |
| Punishment: Slope Active Lever | Holeboard: Nose Pokes | 0.212581 | 0.156078 | 0.464548 | 44 |
| Punishment: AUC Inactive Lever | Open Field: Distance | 0.211718 | 0.157806 | 0.46602 | 44 |
| Punishment: Slope Inactive Lever | Sensitization: Dist (D19-D11) | -0.21225 | 0.16158 | 0.467969 | 43 |
| Open Field: Time Center | Reversal: Initial Latency Acq | -0.21508 | 0.16089 | 0.467969 | 42 |
| Holeboard: Nose Pokes | Reversal: Initial Latency Acq | -0.21438 | 0.162299 | 0.467969 | 42 |
| Reversal: Trials Acq | Reversal: Initial Latency Acq | 0.21382 | 0.163418 | 0.467969 | 42 |
| Delayed Choice: Slope % Omissions | Light-Dark: Distance Light | 0.205992 | 0.169616 | 0.468568 | 44 |
| Punishment: AUC Inactive Lever | Light-Dark: Distance Light | 0.2079 | 0.165611 | 0.468568 | 44 |
| Punishment: AUC Active Lever | Holeboard: Nose Pokes | -0.20691 | 0.167687 | 0.468568 | 44 |
| Open Field: Time Corners | NPP: Time in Novel Side | 0.203637 | 0.169782 | 0.468568 | 45 |
| NPP: Time in Novel Side | Sensitization: Dist (D19-D11) | -0.20531 | 0.171065 | 0.468568 | 44 |
| Delayed Choice: Slope % Drug | Reversal: Trials (Rev-Acq) | 0.210508 | 0.170195 | 0.468568 | 42 |
| IVSA: Reinstatement | Light-Dark: % Time Light | 0.211047 | 0.174303 | 0.474005 | 41 |
| IVSA: Reinstatement | Light-Dark: Resting Dark | -0.20878 | 0.17908 | 0.479698 | 41 |
| Delayed Choice: AUC % Drug | Sensitization: Distance AUC | 0.203557 | 0.179865 | 0.479698 | 43 |
| Punishment: Slope Inactive Lever | Reversal: Trials (Rev-Acq) | -0.20579 | 0.180204 | 0.479698 | 42 |
| Punishment: AUC Inactive Lever | Open Field: Time Corners | 0.20037 | 0.181823 | 0.480624 | 44 |
| Punishment: AUC Inactive Lever | Light-Dark: % Time Light | 0.19926 | 0.184306 | 0.483804 | 44 |
| Delayed Choice: AUC % Omissions | Sensitization: Dist (D19-D11) | 0.199282 | 0.189381 | 0.492311 | 43 |
| Open Field: Time Corners | Reversal: Trials Acq | -0.20128 | 0.190152 | 0.492311 | 42 |
| Open Field: Time Center | NPP: Time in Novel Side | 0.191148 | 0.198072 | 0.509329 | 45 |
| IVSA: Rate of Ext | Light-Dark: Distance Light | 0.198966 | 0.200865 | 0.513019 | 41 |
| Punishment: Slope Inactive Lever | Holeboard: Nose Pokes | -0.191 | 0.203554 | 0.515294 | 44 |
| Delayed Choice: Slope % Omissions | Reversal: Initial Latency Acq | 0.195064 | 0.204482 | 0.515294 | 42 |
| Delayed Choice: Slope % Drug | NPP: Time in Novel Side | -0.18557 | 0.216924 | 0.539455 | 44 |
| Open Field: Time Center | Sensitization: Dist (D19-D11) | 0.186062 | 0.215697 | 0.539455 | 44 |
| Delayed Choice: Slope % Omissions | IVSA: Infusions Acq | 0.181364 | 0.227721 | 0.55984 | 44 |
| Punishment: Slope Inactive Lever | IVSA: Rate of Ext | 0.186953 | 0.229975 | 0.55984 | 41 |
| Punishment: AUC Inactive Lever | Open Field: Time Center | 0.179525 | 0.232549 | 0.55984 | 44 |
| IVSA: Sessions to Acq | NPP: Time in Novel Side | 0.176435 | 0.235488 | 0.55984 | 45 |
| Sensitization: Distance AUC | Reversal: Initial Latency Acq | -0.18295 | 0.234576 | 0.55984 | 42 |
| Open Field: Distance | Reversal: Trials (Rev-Acq) | 0.18267 | 0.235294 | 0.55984 | 42 |
| Sensitization: Dist (D19-D11) | Reversal: Trials (Rev-Acq) | -0.18295 | 0.234559 | 0.55984 | 42 |
| IVSA: Rate of Ext | Reversal: Trials Acq | 0.18629 | 0.237509 | 0.561116 | 40 |
| Delayed Choice: AUC % Omissions | Sensitization: Distance AUC | -0.17904 | 0.239275 | 0.561776 | 43 |
| IVSA: Sessions to Acq | IVSA: Rate of Ext | -0.18259 | 0.241235 | 0.562882 | 41 |
| IVSA: Dose Response AUC | Sensitization: Dist (D19-D11) | -0.18402 | 0.243374 | 0.564388 | 40 |
| IVSA: Rate of Ext | Sensitization: Distance AUC | 0.183372 | 0.245067 | 0.56485 | 40 |
| IVSA: Reinstatement | Reversal: Initial Latency Acq | -0.18257 | 0.247175 | 0.566257 | 40 |
| IVSA: Dose Response AUC | Light-Dark: Distance Light | -0.1785 | 0.252103 | 0.574067 | 41 |
| Sensitization: Dist (D5-D3) | Sensitization: Dist (D19-D11) | 0.171631 | 0.254073 | 0.575088 | 44 |
| Punishment: Slope Inactive Lever | Reversal: Initial Latency Acq | 0.173784 | 0.259244 | 0.576437 | 42 |
| Delayed Choice: AUC % Omissions | Reversal: Trials (Rev-Acq) | 0.17406 | 0.258477 | 0.576437 | 42 |
| Open Field: Time Center | Reversal: Trials (Rev-Acq) | 0.174566 | 0.257075 | 0.576437 | 42 |
| IVSA: Rate of Ext | Light-Dark: Resting Dark | -0.17321 | 0.266668 | 0.584109 | 41 |
| Delayed Choice: AUC % Omissions | Holeboard: Nose Pokes | 0.166559 | 0.268589 | 0.584109 | 44 |
| Holeboard: Nose Pokes | NPP: Time in Novel Side | 0.164898 | 0.268014 | 0.584109 | 45 |
| Delayed Choice: Slope % Drug | Sensitization: Dist (D19-D11) | -0.16838 | 0.268876 | 0.584109 | 43 |
| IVSA: Infusions Acq | Open Field: Distance | 0.163275 | 0.27282 | 0.586763 | 45 |
| NPP: Time in Novel Side | Reversal: Initial Latency Acq | -0.16886 | 0.273202 | 0.586763 | 42 |
| Delayed Choice: AUC % Drug | Reversal: Trials Rev | 0.167941 | 0.275851 | 0.589105 | 42 |
| Delayed Choice: Slope % Drug | Sensitization: Distance AUC | 0.163505 | 0.283181 | 0.601363 | 43 |
| Open Field: Distance | Reversal: Initial Latency Acq | -0.16293 | 0.290633 | 0.613739 | 42 |
| IVSA: Rate of Ext | Open Field: Time Corners | 0.16113 | 0.301966 | 0.630625 | 41 |
| Punishment: Slope Active Lever | Sensitization: Distance AUC | -0.15758 | 0.301239 | 0.630625 | 43 |
| Delayed Choice: Slope % Omissions | Punishment: Slope Inactive Lever | -0.14798 | 0.320872 | 0.639391 | 45 |
| IVSA: Infusions Acq | IVSA: Rate of Ext | -0.15433 | 0.323079 | 0.639391 | 41 |
| IVSA: Rate of Ext | Open Field: Time Center | 0.155693 | 0.318784 | 0.639391 | 41 |
| Delayed Choice: AUC % Drug | Light-Dark: Distance Light | -0.15036 | 0.318568 | 0.639391 | 44 |
| Delayed Choice: Slope % Omissions | Light-Dark: Resting Dark | -0.15039 | 0.318481 | 0.639391 | 44 |
| IVSA: Dose Response AUC | Light-Dark: Resting Dark | 0.157354 | 0.313584 | 0.639391 | 41 |
| Punishment: AUC Active Lever | Light-Dark: % Time Light | -0.1514 | 0.315181 | 0.639391 | 44 |
| IVSA: Reinstatement | Sensitization: Distance AUC | 0.157368 | 0.319589 | 0.639391 | 40 |
| Light-Dark: Distance Light | Reversal: Trials Acq | -0.15294 | 0.321637 | 0.639391 | 42 |
| Holeboard: Nose Pokes | Reversal: Trials Rev | -0.15406 | 0.318056 | 0.639391 | 42 |
| Delayed Choice: AUC % Drug | Open Field: Time Corners | -0.14758 | 0.327699 | 0.641815 | 44 |
| IVSA: Rate of Ext | Light-Dark: % Time Light | 0.152975 | 0.32741 | 0.641815 | 41 |
| Punishment: AUC Inactive Lever | Reversal: Trials (Rev-Acq) | -0.14948 | 0.332831 | 0.648506 | 42 |
| Punishment: AUC Active Lever | Sensitization: Dist (D5-D3) | 0.145191 | 0.34129 | 0.652493 | 43 |
| Punishment: AUC Inactive Lever | Sensitization: Dist (D5-D3) | 0.146113 | 0.338199 | 0.652493 | 43 |
| Holeboard: Nose Pokes | Sensitization: Distance AUC | 0.143386 | 0.341782 | 0.652493 | 44 |
| Light-Dark: % Time Light | Reversal: Trials Rev | -0.14687 | 0.341429 | 0.652493 | 42 |
| Punishment: AUC Active Lever | IVSA: Reinstatement | 0.147544 | 0.345076 | 0.655472 | 41 |
| Delayed Choice: Slope % Omissions | Open Field: Time Corners | 0.140389 | 0.352071 | 0.656064 | 44 |
| IVSA: Dose Response AUC | Open Field: Time Center | -0.14512 | 0.353139 | 0.656064 | 41 |
| Punishment: Slope Active Lever | Light-Dark: Distance Light | -0.14111 | 0.349584 | 0.656064 | 44 |
| Punishment: Slope Inactive Lever | Light-Dark: % Time Light | 0.139315 | 0.355802 | 0.656064 | 44 |
| Punishment: Slope Inactive Lever | Sensitization: Distance AUC | 0.143347 | 0.347525 | 0.656064 | 43 |
| Punishment: Slope Active Lever | Reversal: Trials Rev | -0.14285 | 0.354939 | 0.656064 | 42 |
| Delayed Choice: Slope % Drug | Reversal: Initial Latency Acq | 0.139394 | 0.366827 | 0.67311 | 42 |
| IVSA: Rate of Ext | Open Field: Distance | 0.139988 | 0.370609 | 0.676765 | 41 |
| Punishment: AUC Active Lever | NPP: Time in Novel Side | -0.13395 | 0.374795 | 0.681118 | 44 |
| IVSA: Dose Response AUC | Reversal: Trials Rev | 0.137671 | 0.384609 | 0.692296 | 40 |
| Sensitization: Dist (D19-D11) | Reversal: Trials Rev | -0.13475 | 0.383171 | 0.692296 | 42 |
| IVSA: Infusions Acq | Open Field: Time Center | 0.128238 | 0.390321 | 0.696227 | 45 |
| NPP: Time in Novel Side | Reversal: Trials Acq | -0.13271 | 0.390477 | 0.696227 | 42 |
| Delayed Choice: Slope % Drug | Punishment: AUC Active Lever | 0.125231 | 0.401619 | 0.706103 | 45 |
| IVSA: Rate of Ext | NPP: Time in Novel Side | -0.13153 | 0.400486 | 0.706103 | 41 |
| IVSA: Rate of Ext | Reversal: Trials (Rev-Acq) | -0.1333 | 0.400021 | 0.706103 | 40 |
| Delayed Choice: AUC % Omissions | Light-Dark: Distance Light | 0.124691 | 0.409 | 0.715751 | 44 |
| Punishment: Slope Inactive Lever | Sensitization: Dist (D5-D3) | 0.125428 | 0.411663 | 0.717091 | 43 |
| Delayed Choice: AUC % Drug | Open Field: Distance | -0.1197 | 0.428137 | 0.737265 | 44 |
| Punishment: Slope Active Lever | Light-Dark: % Time Light | -0.11946 | 0.429096 | 0.737265 | 44 |
| Punishment: AUC Active Lever | Sensitization: Distance AUC | 0.121476 | 0.42667 | 0.737265 | 43 |
| Punishment: AUC Inactive Lever | Reversal: Initial Latency Acq | 0.119944 | 0.438034 | 0.749216 | 42 |
| Punishment: AUC Inactive Lever | Reversal: Trials Acq | 0.118186 | 0.444824 | 0.757404 | 42 |
| Punishment: AUC Active Lever | Light-Dark: Distance Light | -0.11218 | 0.457921 | 0.76001 | 44 |
| IVSA: Sessions to Acq | Holeboard: Nose Pokes | 0.112531 | 0.451392 | 0.76001 | 45 |
| Delayed Choice: Slope % Omissions | NPP: Time in Novel Side | 0.112376 | 0.457144 | 0.76001 | 44 |
| NPP: Time in Novel Side | Sensitization: Distance AUC | -0.11206 | 0.458419 | 0.76001 | 44 |
| Sensitization: Dist (D19-D11) | Reversal: Trials Acq | 0.114944 | 0.457499 | 0.76001 | 42 |
| IVSA: Infusions Acq | Reversal: Initial Latency Acq | 0.115715 | 0.454467 | 0.76001 | 42 |
| Delayed Choice: Slope % Omissions | IVSA: Rate of Ext | 0.115309 | 0.46154 | 0.761844 | 41 |
| IVSA: Reinstatement | Reversal: Trials Rev | 0.113691 | 0.47344 | 0.778088 | 40 |
| Punishment: AUC Inactive Lever | Holeboard: Nose Pokes | -0.10663 | 0.480618 | 0.779714 | 44 |
| Light-Dark: Resting Dark | Sensitization: Dist (D5-D3) | 0.10663 | 0.480618 | 0.779714 | 44 |
| Light-Dark: % Time Light | Sensitization: Dist (D5-D3) | -0.10675 | 0.480107 | 0.779714 | 44 |
| Light-Dark: Distance Light | Reversal: Trials (Rev-Acq) | 0.107583 | 0.48699 | 0.786676 | 42 |
| IVSA: Infusions Acq | Open Field: Time Corners | 0.102451 | 0.493177 | 0.79328 | 45 |
| Light-Dark: % Time Light | Reversal: Trials Acq | -0.10543 | 0.4958 | 0.79412 | 42 |
| Delayed Choice: Slope % Drug | IVSA: Rate of Ext | 0.105557 | 0.500518 | 0.796872 | 41 |
| Delayed Choice: AUC % Drug | Sensitization: Dist (D19-D11) | 0.102767 | 0.501734 | 0.796872 | 43 |
| Delayed Choice: AUC % Drug | IVSA: Dose Response AUC | 0.102537 | 0.512922 | 0.805922 | 41 |
| Delayed Choice: AUC % Drug | Open Field: Time Center | -0.09689 | 0.521824 | 0.805922 | 44 |
| IVSA: Reinstatement | Light-Dark: Distance Light | 0.10228 | 0.513982 | 0.805922 | 41 |
| IVSA: Infusions Acq | Holeboard: Nose Pokes | -0.09621 | 0.520031 | 0.805922 | 45 |
| Holeboard: Nose Pokes | Sensitization: Dist (D5-D3) | 0.096762 | 0.522357 | 0.805922 | 44 |
| NPP: Time in Novel Side | Reversal: Trials Rev | -0.09987 | 0.518939 | 0.805922 | 42 |
| Sensitization: Dist (D5-D3) | Reversal: Trials (Rev-Acq) | -0.10014 | 0.517769 | 0.805922 | 42 |
| Delayed Choice: Slope % Omissions | IVSA: Sessions to Acq | -0.0903 | 0.550645 | 0.810225 | 44 |
| IVSA: Infusions Acq | IVSA: Reinstatement | 0.095821 | 0.541046 | 0.810225 | 41 |
| Punishment: Slope Active Lever | Open Field: Time Center | -0.09072 | 0.548781 | 0.810225 | 44 |
| IVSA: Sessions to Acq | Light-Dark: Resting Dark | 0.09073 | 0.54417 | 0.810225 | 45 |
| Delayed Choice: AUC % Omissions | NPP: Time in Novel Side | 0.09257 | 0.54062 | 0.810225 | 44 |
| Light-Dark: Distance Light | NPP: Time in Novel Side | 0.088754 | 0.553011 | 0.810225 | 45 |
| IVSA: Reinstatement | Sensitization: Dist (D19-D11) | -0.0944 | 0.552058 | 0.810225 | 40 |
| Sensitization: Dist (D5-D3) | Reversal: Trials Acq | 0.095352 | 0.538098 | 0.810225 | 42 |
| Open Field: Time Center | Reversal: Trials Rev | 0.095141 | 0.539004 | 0.810225 | 42 |
| Sensitization: Dist (D5-D3) | Reversal: Initial Latency Acq | -0.09739 | 0.529396 | 0.810225 | 42 |
| Punishment: AUC Active Lever | Reversal: Trials (Rev-Acq) | -0.09556 | 0.537193 | 0.810225 | 42 |
| Open Field: Time Corners | Reversal: Trials (Rev-Acq) | 0.095493 | 0.537495 | 0.810225 | 42 |
| Holeboard: Nose Pokes | Reversal: Trials (Rev-Acq) | -0.09274 | 0.549319 | 0.810225 | 42 |
| Light-Dark: % Time Light | Sensitization: Dist (D19-D11) | 0.089238 | 0.555348 | 0.810507 | 44 |
| Delayed Choice: AUC % Omissions | Open Field: Time Center | 0.086396 | 0.568062 | 0.822711 | 44 |
| Light-Dark: Resting Dark | Reversal: Initial Latency Acq | 0.088654 | 0.567144 | 0.822711 | 42 |
| Delayed Choice: Slope % Omissions | Punishment: AUC Active Lever | -0.08458 | 0.571916 | 0.82513 | 45 |
| Punishment: AUC Active Lever | Light-Dark: Resting Dark | 0.083441 | 0.581418 | 0.829344 | 44 |
| Delayed Choice: AUC % Drug | NPP: Time in Novel Side | -0.08431 | 0.577489 | 0.829344 | 44 |
| Open Field: Distance | Sensitization: Dist (D19-D11) | 0.083688 | 0.580298 | 0.829344 | 44 |
| Punishment: Slope Inactive Lever | Light-Dark: Resting Dark | -0.08134 | 0.590982 | 0.839817 | 44 |
| Punishment: AUC Active Lever | IVSA: Rate of Ext | 0.08064 | 0.607217 | 0.853264 | 41 |
| Delayed Choice: Slope % Omissions | Light-Dark: % Time Light | 0.078186 | 0.605519 | 0.853264 | 44 |
| Delayed Choice: Slope % Drug | Reversal: Trials Rev | 0.080623 | 0.602893 | 0.853264 | 42 |
| IVSA: Sessions to Acq | Light-Dark: % Time Light | -0.07575 | 0.612799 | 0.857919 | 45 |
| IVSA: Dose Response AUC | IVSA: Rate of Ext | 0.077922 | 0.619423 | 0.860815 | 41 |
| Delayed Choice: AUC % Omissions | Reversal: Trials Rev | -0.07716 | 0.61862 | 0.860815 | 42 |
| NPP: Time in Novel Side | Reversal: Trials (Rev-Acq) | 0.076256 | 0.622732 | 0.862244 | 42 |
| Punishment: AUC Inactive Lever | IVSA: Rate of Ext | 0.075204 | 0.63173 | 0.862594 | 41 |
| IVSA: Sessions to Acq | Open Field: Distance | -0.07124 | 0.634168 | 0.862594 | 45 |
| IVSA: Infusions Acq | Sensitization: Dist (D19-D11) | -0.07296 | 0.629916 | 0.862594 | 44 |
| Open Field: Distance | Reversal: Trials Rev | 0.073716 | 0.634394 | 0.862594 | 42 |
| Light-Dark: Distance Light | Reversal: Initial Latency Acq | -0.07491 | 0.628882 | 0.862594 | 42 |
| Light-Dark: Resting Dark | Reversal: Trials Acq | 0.072659 | 0.639275 | 0.866114 | 42 |
| Punishment: Slope Active Lever | Open Field: Time Corners | 0.067283 | 0.656838 | 0.886731 | 44 |
| Punishment: AUC Inactive Lever | NPP: Time in Novel Side | -0.06611 | 0.662443 | 0.89078 | 44 |
| Light-Dark: Distance Light | Reversal: Trials Rev | 0.067235 | 0.66455 | 0.89078 | 42 |
| Delayed Choice: Slope % Drug | Open Field: Distance | 0.064693 | 0.669275 | 0.890796 | 44 |
| Punishment: Slope Active Lever | Light-Dark: Resting Dark | 0.064693 | 0.669275 | 0.890796 | 44 |
| IVSA: Dose Response AUC | Holeboard: Nose Pokes | -0.06539 | 0.676978 | 0.894748 | 41 |
| Light-Dark: % Time Light | NPP: Time in Novel Side | -0.06268 | 0.675566 | 0.894748 | 45 |
| IVSA: Sessions to Acq | Light-Dark: Distance Light | -0.06072 | 0.685154 | 0.902398 | 45 |
| Punishment: AUC Inactive Lever | Sensitization: Dist (D19-D11) | -0.06113 | 0.689947 | 0.905556 | 43 |
| Punishment: Slope Active Lever | Open Field: Distance | -0.05865 | 0.698633 | 0.911504 | 44 |
| Reversal: Initial Latency Acq | Reversal: Trials (Rev-Acq) | -0.0599 | 0.699302 | 0.911504 | 42 |
| IVSA: Rate of Ext | Reversal: Trials Rev | 0.060692 | 0.702601 | 0.912657 | 40 |
| IVSA: Reinstatement | Open Field: Distance | 0.058897 | 0.707543 | 0.915929 | 41 |
| Delayed Choice: AUC % Omissions | Open Field: Time Corners | 0.052208 | 0.73041 | 0.925947 | 44 |
| IVSA: Rate of Ext | Holeboard: Nose Pokes | 0.053307 | 0.734233 | 0.925947 | 41 |
| Light-Dark: Resting Dark | NPP: Time in Novel Side | -0.05024 | 0.737328 | 0.925947 | 45 |
| Light-Dark: Resting Dark | Sensitization: Dist (D19-D11) | -0.05347 | 0.724151 | 0.925947 | 44 |
| Delayed Choice: AUC % Omissions | Reversal: Initial Latency Acq | 0.052329 | 0.735853 | 0.925947 | 42 |
| IVSA: Rate of Ext | Reversal: Initial Latency Acq | -0.05648 | 0.722395 | 0.925947 | 40 |
| Sensitization: Dist (D19-D11) | Reversal: Initial Latency Acq | -0.0544 | 0.725776 | 0.925947 | 42 |
| Delayed Choice: Slope % Omissions | Reversal: Trials (Rev-Acq) | 0.052964 | 0.732766 | 0.925947 | 42 |
| Light-Dark: % Time Light | Reversal: Trials (Rev-Acq) | -0.05405 | 0.727475 | 0.925947 | 42 |
| IVSA: Sessions to Acq | Reversal: Initial Latency Acq | -0.05096 | 0.74254 | 0.929404 | 42 |
| IVSA: Dose Response AUC | Reversal: Trials Acq | 0.050806 | 0.749323 | 0.934799 | 40 |
| IVSA: Dose Response AUC | Open Field: Time Corners | 0.049532 | 0.752439 | 0.935599 | 41 |
| Holeboard: Nose Pokes | Reversal: Trials Acq | -0.04764 | 0.758774 | 0.93731 | 42 |
| IVSA: Reinstatement | Reversal: Trials (Rev-Acq) | 0.048987 | 0.758024 | 0.93731 | 40 |
| Delayed Choice: AUC % Drug | IVSA: Rate of Ext | 0.041981 | 0.789242 | 0.939883 | 41 |
| Delayed Choice: AUC % Omissions | Open Field: Distance | 0.044617 | 0.768431 | 0.939883 | 44 |
| IVSA: Dose Response AUC | Open Field: Distance | -0.04425 | 0.778149 | 0.939883 | 41 |
| Delayed Choice: Slope % Drug | Open Field: Time Corners | -0.03694 | 0.807436 | 0.939883 | 44 |
| Punishment: AUC Active Lever | Open Field: Time Corners | -0.03867 | 0.798618 | 0.939883 | 44 |
| IVSA: Sessions to Acq | Open Field: Time Corners | -0.04071 | 0.785859 | 0.939883 | 45 |
| IVSA: Reinstatement | Open Field: Time Corners | 0.036999 | 0.81378 | 0.939883 | 41 |
| Punishment: AUC Active Lever | Open Field: Time Center | -0.03472 | 0.818809 | 0.939883 | 44 |
| IVSA: Sessions to Acq | Open Field: Time Center | -0.03689 | 0.805526 | 0.939883 | 45 |
| IVSA: Reinstatement | Open Field: Time Center | 0.042436 | 0.787012 | 0.939883 | 41 |
| Punishment: Slope Inactive Lever | Light-Dark: Distance Light | 0.032933 | 0.827992 | 0.939883 | 44 |
| Delayed Choice: Slope % Drug | Light-Dark: % Time Light | 0.039408 | 0.794846 | 0.939883 | 44 |
| Delayed Choice: Slope % Omissions | Holeboard: Nose Pokes | 0.039679 | 0.793465 | 0.939883 | 44 |
| IVSA: Reinstatement | Holeboard: Nose Pokes | -0.03692 | 0.814154 | 0.939883 | 41 |
| Delayed Choice: Slope % Drug | Sensitization: Dist (D5-D3) | 0.033333 | 0.827916 | 0.939883 | 43 |
| Punishment: Slope Active Lever | Sensitization: Dist (D5-D3) | -0.0386 | 0.801222 | 0.939883 | 43 |
| IVSA: Sessions to Acq | Sensitization: Dist (D19-D11) | -0.03645 | 0.809926 | 0.939883 | 44 |
| IVSA: Rate of Ext | Sensitization: Dist (D19-D11) | 0.036869 | 0.816689 | 0.939883 | 40 |
| Holeboard: Nose Pokes | Sensitization: Dist (D19-D11) | 0.034968 | 0.817544 | 0.939883 | 44 |
| Delayed Choice: Slope % Omissions | Reversal: Trials Acq | 0.034134 | 0.825899 | 0.939883 | 42 |
| IVSA: Reinstatement | Reversal: Trials Acq | 0.040841 | 0.797333 | 0.939883 | 40 |
| Delayed Choice: Slope % Omissions | Reversal: Trials Rev | 0.039353 | 0.79979 | 0.939883 | 42 |
| Open Field: Time Corners | Reversal: Trials Rev | 0.037774 | 0.807664 | 0.939883 | 42 |
| Light-Dark: Resting Dark | Reversal: Trials Rev | 0.034603 | 0.823544 | 0.939883 | 42 |
| Punishment: AUC Active Lever | Reversal: Initial Latency Acq | 0.045666 | 0.768493 | 0.939883 | 42 |
| IVSA: Infusions Acq | Reversal: Trials (Rev-Acq) | -0.04038 | 0.794664 | 0.939883 | 42 |
| Sensitization: Distance AUC | Reversal: Trials (Rev-Acq) | 0.037704 | 0.808016 | 0.939883 | 42 |
| Punishment: Slope Inactive Lever | Reversal: Trials Rev | 0.033053 | 0.831333 | 0.940841 | 42 |
| Punishment: Slope Active Lever | Reversal: Trials (Rev-Acq) | 0.032559 | 0.833815 | 0.940841 | 42 |
| Punishment: Slope Active Lever | IVSA: Reinstatement | -0.03232 | 0.837001 | 0.941627 | 41 |
| Delayed Choice: Slope % Omissions | Punishment: AUC Inactive Lever | 0.028347 | 0.849983 | 0.94221 | 45 |
| NPP: Time in Novel Side | Sensitization: Dist (D5-D3) | -0.02936 | 0.846436 | 0.94221 | 44 |
| Delayed Choice: AUC % Drug | Reversal: Initial Latency Acq | -0.02988 | 0.847319 | 0.94221 | 42 |
| Light-Dark: % Time Light | Reversal: Initial Latency Acq | 0.029457 | 0.849455 | 0.94221 | 42 |
| Reversal: Trials Rev | Reversal: Initial Latency Acq | 0.030375 | 0.844824 | 0.94221 | 42 |
| Delayed Choice: AUC % Omissions | Light-Dark: % Time Light | -0.02746 | 0.856241 | 0.946372 | 44 |
| Delayed Choice: AUC % Drug | IVSA: Reinstatement | 0.026806 | 0.864517 | 0.94721 | 41 |
| Open Field: Time Corners | Sensitization: Dist (D19-D11) | 0.02621 | 0.862727 | 0.94721 | 44 |
| IVSA: Dose Response AUC | Reversal: Initial Latency Acq | -0.02731 | 0.863702 | 0.94721 | 40 |
| IVSA: Infusions Acq | Light-Dark: Resting Dark | -0.02509 | 0.86704 | 0.947229 | 45 |
| Delayed Choice: Slope % Drug | Delayed Choice: Slope % Omissions | -0.02407 | 0.872435 | 0.950375 | 45 |
| Punishment: Slope Active Lever | NPP: Time in Novel Side | -0.02368 | 0.875856 | 0.951361 | 44 |
| IVSA: Infusions Acq | Light-Dark: % Time Light | -0.0229 | 0.87859 | 0.951596 | 45 |
| IVSA: Dose Response AUC | Sensitization: Distance AUC | 0.023418 | 0.88297 | 0.953608 | 40 |
| Delayed Choice: Slope % Drug | Light-Dark: Distance Light | 0.021277 | 0.888381 | 0.956718 | 44 |
| Punishment: Slope Inactive Lever | Open Field: Time Corners | 0.019796 | 0.896104 | 0.962294 | 44 |
| Delayed Choice: Slope % Drug | Open Field: Time Center | 0.0177 | 0.907058 | 0.966641 | 44 |
| IVSA: Dose Response AUC | Sensitization: Dist (D5-D3) | -0.01872 | 0.90634 | 0.966641 | 40 |
| Punishment: AUC Inactive Lever | Reversal: Trials Rev | -0.01797 | 0.907824 | 0.966641 | 42 |
| Delayed Choice: AUC % Drug | Delayed Choice: Slope % Omissions | -0.01562 | 0.917006 | 0.968423 | 45 |
| Delayed Choice: AUC % Omissions | Light-Dark: Resting Dark | 0.012342 | 0.935117 | 0.968423 | 44 |
| Delayed Choice: Slope % Drug | Light-Dark: Resting Dark | -0.01449 | 0.923843 | 0.968423 | 44 |
| Delayed Choice: Slope % Omissions | Sensitization: Dist (D5-D3) | 0.014107 | 0.92672 | 0.968423 | 43 |
| Open Field: Time Corners | Sensitization: Dist (D5-D3) | -0.01511 | 0.920612 | 0.968423 | 44 |
| Punishment: Slope Active Lever | Sensitization: Dist (D19-D11) | -0.01265 | 0.934279 | 0.968423 | 43 |
| Sensitization: Distance AUC | Reversal: Trials Acq | 0.017055 | 0.912504 | 0.968423 | 42 |
| Delayed Choice: AUC % Drug | Reversal: Trials (Rev-Acq) | 0.013743 | 0.929449 | 0.968423 | 42 |
| IVSA: Sessions to Acq | Reversal: Trials (Rev-Acq) | -0.01297 | 0.933413 | 0.968423 | 42 |
| IVSA: Dose Response AUC | Reversal: Trials (Rev-Acq) | 0.013046 | 0.934645 | 0.968423 | 40 |
| Punishment: AUC Active Lever | Open Field: Distance | -0.00845 | 0.955559 | 0.97622 | 44 |
| IVSA: Infusions Acq | NPP: Time in Novel Side | -0.00861 | 0.954169 | 0.97622 | 45 |
| Open Field: Time Center | Sensitization: Dist (D5-D3) | 0.008572 | 0.954911 | 0.97622 | 44 |
| Punishment: AUC Active Lever | Sensitization: Dist (D19-D11) | -0.00856 | 0.955475 | 0.97622 | 43 |
| Sensitization: Dist (D5-D3) | Reversal: Trials Rev | 0.009303 | 0.95221 | 0.97622 | 42 |
| Punishment: Slope Inactive Lever | Open Field: Distance | 0.005735 | 0.969824 | 0.988122 | 44 |
| Open Field: Distance | Sensitization: Dist (D5-D3) | 0.004379 | 0.97696 | 0.990056 | 44 |
| Light-Dark: Distance Light | Sensitization: Dist (D5-D3) | -0.00438 | 0.976959 | 0.990056 | 44 |
| Delayed Choice: AUC % Omissions | IVSA: Rate of Ext | -0.00189 | 0.990407 | 0.990407 | 41 |
| Punishment: Slope Inactive Lever | Open Field: Time Center | -0.00278 | 0.985396 | 0.990407 | 44 |
| IVSA: Infusions Acq | Light-Dark: Distance Light | 0.003758 | 0.979998 | 0.990407 | 45 |
| Sensitization: Distance AUC | Reversal: Trials Rev | 0.002255 | 0.988408 | 0.990407 | 42 |
| Light-Dark: Resting Dark | Reversal: Trials (Rev-Acq) | -0.0024 | 0.987684 | 0.990407 | 42 |

We then investigated the data from the choice and punishment phases in regard to previously published strain surveys for open field activity, light–dark exploration, hole-board testing, novelty place preference, cocaine sensitization, and reversal learning. Locomotor and affect-related measures (open field and light–dark) were strongly intercorrelated (e.g., open field distance and time in center, ρ = 0.93, df = 45, p_adj = 3.84 × 10^−19^; distance and time in corners, ρ = 0.90, df = 45, p_adj = 2.28 × 10^−15^) but showed minimal association with choice or punishment variables (typically ρ < 0.20; Table 4). Similarly, exploratory measures (hole-board responses, novelty place preference) and cognitive flexibility (reversal learning) exhibited weak or inconsistent correlations (generally ρ < 0.25; Table 4).

Our PCA further supported the structure of relationships among behavioral measures (Fig. 3d). The first two principal components accounted for 19.1% and 17.5% of the variance, respectively. Cocaine choice and punishment measures showed partial clustering, with punishment AUC variables and IVSA intake measures (e.g., infusions during acquisition) loading in a similar direction, consistent with a shared dimension of drug-taking and punishment resistance. In contrast, omission-based choice measures and sessions to acquisition loaded in the opposite direction, reflecting reduced drug engagement. Notably, slope measures diverged from their corresponding AUC measures. Slope of % cocaine during the choice phase and active lever pressing with increasing shock slope during the punishment phase loaded in directions opposite to their respective AUC variables, indicating that these measures capture distinct aspects of behavior. This separation likely reflects the influence of baseline response levels on slope metrics, which capture changes in responding across conditions, in contrast to AUC measures that reflect overall response output. Additionally, the opposing orientation of delayed choice and punishment slope measures suggests that these variables reflect different responses to task-specific manipulations of cost. Locomotor and affect-related measures (open field and light–dark) formed a separate cluster, primarily along PC1, while exploratory and cognitive measures were more widely distributed. Together, these results indicate that cocaine choice, intake, and resistance to foot shock form a coherent behavioral dimension that is largely dissociable from other behaviors and is associated with change in reward value.

## Discussion

Here, we examined how genetic background variation shapes cocaine seeking behavior when individuals are offered choices between drug or a natural reward and when they incur adverse consequences for their behavior. We found that behaviors associated with both choice and punishment vary widely and are heritable. Strain differences became more striking as cocaine infusions grew more costly, suggesting that the response to a change in reward value is under genetic control. While sex alone had little influence on any measure, the effect of sex consistently depended on genetic background, as reflected in significant strain × sex interactions for food and cocaine self-administration, concurrent choice, and omissions. This pattern did not extend to punished responding, where strain by sex interactions were absent or marginal. When a delay between response and outcome delivery was imposed, choice tended to shift toward cocaine than food reward. During punishment testing, a subset of strains continued to seek cocaine through escalating foot shock, although all strains reduced their responding, with most exhibiting complete cessation of responding. Within both choice and punishment assays, two measures describe the response to change in reward value: 1) the overall level of response integrated across the cost gradient represented by AUC and 2) the rate at which response changes as cost rises represented as slope. Our results show that AUC was moderately heritable in both choice and punishment assays, whereas slope was consistently less so, suggesting that genetic background influences overall value an animal places on a reward more tightly than the rate at which it revises that value as cost increases. That said, the significant interactions between strain and delay or shock intensity indicate that average slope does differ across strains, even though slope’s low heritability suggests this genotype effect is small relative to individual-level variability. Thus, genotype appears to shape both the overall response level and, to a lesser extent, the shape of the response function. Together, we found that cocaine choice and punishment resistance form a single coherent behavioral dimension with previously collected data on cocaine intake yet are largely dissociable from measures of general activity, anxiety-like behavior, and cognitive performance.

A notable finding was that with increasing delays between lever press and outcome delivery, choice shifted behavior toward cocaine and away from food. One explanation for this finding is that the reinforcing effects of intravenous cocaine are inherently delayed compared to the immediate delivery of a food pellet, as the pharmacological effects of the drug are not experienced immediately upon infusion. Therefore, imposing equivalent delays on both options disproportionately devalues the food reward more than the cocaine (Canchy et al. 2021). Moreover, we observed that strains exhibiting the highest levels of cocaine choice generally made the fewest omissions, even at the longest delay, indicating that strong drug preference was primarily expressed in animals that remained engaged in the task despite increasing costs. That high cocaine choice was only observed in a subset of strains is consistent with previous studies in rats (Cantin et al. 2010; Lenoir et al. 2007). In contrast, strains with elevated omission rates rarely displayed high cocaine choice, perhaps indicating that a willingness to continue responding under delayed conditions may be linked with overall cocaine choice. From a translational perspective, this pattern may be particularly relevant because persistent drug seeking despite increasing costs or barriers is a hallmark of addictive behavior (Everitt and Robbins 2005). Notably, both choice and omissions showed significant strain by sex interactions, indicating that the extent to which sex influences engagement with preference for cocaine over food depended on genetic background. Separately, when we related choice behavior to previously collected data in these same strains, we found that greater cocaine choice associated positively with faster acquisition of self-administration and a trend toward a larger infusion rate (Dickson et al. 2025). These strain differences in choice loaded distinctly in the PCA with measures of general activity, anxiety-like behavior and cognitive performance, suggesting that the variation across strains reflects processes specific to drug valuation rather than broad differences in how strains behave in an operant setting (Bailey et al. 2021; Schoenrock et al. 2022).

During the punishment assay, all strains reduced active lever pressing as shock intensity increased, indicating that all strains are sensitive to punishment. However, the degree of suppression varied considerably across strains. Our work identifies a subset of strains that relative persistence of cocaine self-administration as shock intensity climbed, similar to punishment-resistant, compulsive-like drug seeking in a minority of individuals in previous studies (Deroche-Gamonet et al. 2004; Pelloux et al. 2007). Our results extend these observations, showing that this resistant phenotype has a reproducible, strain-dependent basis, thus indicating a genetic contribution. As the slope of response is constrained by how much an animal responded when no shock was delivered, slope and AUC are best interpreted together, and in this context, AUC provides the more direct index of punishment resistance. We also observed elevated inactive lever pressing in a small number of strains as shock increased, which may reflect a shift toward alternative or exploratory behavior rather than direct suppression of behavior. In relation to previous data on these strains, active lever pressing under punishment showed the strongest relationship with infusions during acquisition of self-administration (Dickson et al. 2025). In the PCA, punishment resistance loaded together with cocaine choice and intake along a shared axis, but like with choice measures, there was little association with general activity and estimates of anxiety or cognition, reinforcing the conclusion that this dimension reflects processes specific to drug valuation and resistance to adverse consequences (Bailey et al. 2021; Schoenrock et al. 2022). Interestingly, unlike cocaine choice, food and drug intake, and omissions, punishment resistance showed little evidence of a strain by sex interaction (active lever presses: p = 0.071; inactive lever presses: p = 0.126), suggesting that genetic modulation of sex differences may be stronger in reward-seeking and motivational processes rather than the suppression of behavior by aversive consequences.

Several limitations should be considered when interpreting these findings. First, although we describe delay and shock manipulations as cost gradients, they are distinct from traditional dose-response assessments of cocaine reinforcement. All strains were trained and tested using a single cocaine dose selected based on prior data from the CC founder strains (Dickson et al. 2025), and therefore the present study cannot determine how genetic influences on cocaine choice or punishment resistance may vary across different cocaine doses. It remains possible that strains differ in their cocaine dose-response functions in ways that disadvantage the current design. Second, choice behavior was assessed using a single alternative non-drug reward, food pellets. Because genetic background may influence the valuation of food as well as cocaine, strain differences in cocaine choice could partly reflect variation in sensitivity to the alternative reward rather than drug value alone. Future studies incorporating additional non-drug reinforcers will be important for determining the generality of these effects. Third, punishment resistance was assessed using foot shock as the sole adverse consequence. While foot shock is widely used to model punishment-sensitive drug taking, genetic influence on persistence of cocaine seeking may differ when costs take other forms.

Fourth, although we detected significant strain × sex interactions for several measures, sample sizes per strain and sex combination were limited, and the study was not powered to resolve which strains drive these effects. These interactions should be interpreted as evidence of aggregate genetic modulation of sex differences rather than definitive strain-level characterization. Relatedly, the lack of a significant strain by sex interaction for punishment resistance does not rule out a true effect going undetected. Finally, the principal component and correlational analyses relating choice and punishment measures to previously collected behavioral data were conducted at the strain level using independent cohorts of animals rather than the same subjects. Although this approach is useful for identifying genetically mediated relationships among traits, it does not allow conclusions regarding whether these behaviors covary within individuals. Future studies examining multiple cocaine doses, alternative rewards, and different forms of adverse consequences within the same animals will help further define the genetic architecture underlying addiction-relevant behavior.

Using choice and punishment procedures allowed us to explore addiction-relevant behaviors beyond those measured by conventional intravenous self-administration paradigms. These assays revealed substantial genetic variation in both cocaine preference and the persistence of drug seeking despite adverse consequences. Together, the findings suggest that vulnerability to addiction reflects multiple behavioral processes, including reward valuation, sensitivity to delayed reinforcement, and resistance to punishment, all of which are influenced by genetic background and each dissociable from more general behavioral differences. Because these processes are heritable and expressed most strongly in a subset of strains, they offer tractable endpoints for identifying the genes that shape vulnerability to cocaine use disorder and evaluating preclinical efficacy of novel therapeutics.

## Declarations

### Ethics approval

All procedures involving animals were approved by JAX Animal Care and Use Committee (AUS# 100007, Chesler, PI) and conducted in compliance with National Institutes of Health Guidelines for the Care and Use of Laboratory Animals 8th Edition.

### Consent to participate

This is not applicable.

### Consent to publish

This is not applicable.

### Data availability

All data presented in the study is available on the Mouse Phenome Database (http://phenome.jax.org), a National Institutes of Health supported open data repository.

### Code availability

The MED-PC task programs used for the choice and punishment procedure are available at https://github.com/TheJacksonLaboratory/CSNA/tree/master/analysis/ChoicePunishment. The analysis code is available at [link to be added].

### Authors contributions

EC. YS, and UD designed the choice and punishment assays in EC’s lab with technical assistance from AA and TW. Mice were tested by AA, TW, YK, and CI. LG and JB coordinated mouse colonies and testing. JJ, JB and LT provided technical, analysis, and interpretation support related to the choice and punishment studies. TW performed statistical analyses in consultation with VP and EC. TW created figures. TW drafted the manuscript which was edited by EC, YS, and HF.

## Acknowledgements

Cocaine hydrochloride was provided by the NIDA Drug Supply Program. The authors gratefully acknowledge Surgical Services at The Jackson Laboratory for technical assistance with jugular catheter implantation. Dr Marco Venniro consulted on the Choice and Punishment assays. This research was supported [in part] by the Intramural Research Program of the National Institutes of Health (NIH). The contributions of the NIH author are considered Works of the United States Government. The findings and conclusions presented in this paper are those of the author and do not necessarily reflect the views of the NIH or the U.S. Department of Health and Human Services.

## References

Ahmed SH (2010) Validation crisis in animal models of drug addiction: beyond non-disordered drug use toward drug addiction. Neurosci Biobehav Rev 35:172–184. 10.1016/j.neubiorev.2010.04.005

Anthony JC, Warner LA, Kessler RC (1994) Comparative epidemiology of dependence on tobacco, alcohol, controlled substances, and inhalants: basic findings from the National Comorbidity Survey. Exp Clin Psychopharmacol 2:244–268. 10.1037/1064-1297.2.3.244

Augier E, Barbier E, Dulman RS et al (2018) A molecular mechanism for choosing alcohol over an alternative reward. Science 360:1321–1326. 10.1126/science.aao1157

Bailey LS, Bagley JR, Dodd R, Olson A, Bolduc M, Philip VM, Reinholdt LG, Sukoff Rizzo SJ, Tarantino L, Gagnon L, Chesler EJ, Jentsch JD (2021) Heritable variation in locomotion, reward sensitivity and impulsive behaviors in a genetically diverse inbred mouse panel. Genes Brain Behav 20:e12773. 10.1111/gbb.12773

Bailey LS, Bagley JR, Wherry JD, Chesler EJ, Karkhanis A, Jentsch JD, Tarantino LM (2023) Repeated dosing with cocaine produces strain-dependent effects on responding for conditioned reinforcement in Collaborative Cross mice. Psychopharmacology 240:561–573. 10.1007/s00213-022-06256-9

Banks ML, Negus SS (2012) Preclinical determinants of drug choice under concurrent schedules of drug self-administration. Adv Pharmacol Sci 2012:281768. 10.1155/2012/281768

Banks ML, Negus SS (2017) Insights from preclinical choice models on treating drug addiction. Trends Pharmacol Sci 38:181–194. 10.1016/j.tips.2016.11.002

Bates D, Mächler M, Bolker B, Walker S (2015) Fitting linear mixed-effects models using lme4. J Stat Softw 67:1–48. 10.18637/jss.v067.i01

Bentzley BS, Han SS, Neuner S, Humphreys K, Kampman KM, Halpern CH (2021) Comparison of treatments for cocaine use disorder among adults: a systematic review and meta-analysis. JAMA Netw Open 4:e218049. 10.1001/jamanetworkopen.2021.8049

Binh Tran TD, Nguyen H, Sodergren E, Center for Systems Neurogenetics of Addiction, Dickson PE, Wright SN, Philip VM, Weinstock GM, Chesler EJ, Zhou Y, Bubier JA (2023) Microbial glutamate metabolism predicts intravenous cocaine self-administration in diversity outbred mice. Neuropharmacology 226:109409. 10.1016/j.neuropharm.2022.109409

Brady JV (1991) Animal models for assessing drugs of abuse. Neurosci Biobehav Rev 15:35–43. 10.1016/s0149-7634(05)80089-2

Buchholz J, Saxon AJ (2019) Medications to treat cocaine use disorders: current options. Curr Opin Psychiatry 32:275–281. 10.1097/YCO.0000000000000518

Canchy L, Girardeau P, Durand A, Vouillac-Mendoza C, Ahmed SH (2021) Pharmacokinetics trumps pharmacodynamics during cocaine choice: a reconciliation with the dopamine hypothesis of addiction. Neuropsychopharmacology 46:288–296. 10.1038/s41386-020-0786-9

Cantin L, Lenoir M, Augier E, Vanhille N, Dubreucq S, Serre F, Vouillac C, Ahmed SH (2010) Cocaine is low on the value ladder of rats: possible evidence for resilience to addiction. PLoS One 5:e11592. 10.1371/journal.pone.0011592

Chan B, Kondo K, Freeman M, Ayers C, Montgomery J, Kansagara D (2019) Pharmacotherapy for cocaine use disorder—a systematic review and meta-analysis. J Gen Intern Med 34:2858–2873. 10.1007/s11606-019-05074-8

Chesler EJ, Miller DR, Branstetter LR, Galloway LD, Jackson BL, Philip VM, Voy BH, Culiat CT, Threadgill DW, Williams RW, Churchill GA, Johnson DK, Manly KF (2008) The Collaborative Cross at Oak Ridge National Laboratory: developing a powerful resource for systems genetics. Mamm Genome 19:382–389. 10.1007/s00335-008-9135-8

Churchill GA, Airey DC, Allayee H et al (2004) The Collaborative Cross, a community resource for the genetic analysis of complex traits. Nat Genet 36:1133–1137. 10.1038/ng1104-1133

Denney B, Buckeridge C, Duvvuri S (2015) Simple, automatic noncompartmental analysis: the PKNCA R package. J Pharmacokinet Pharmacodyn 42:S65–S66

Deroche-Gamonet V, Belin D, Piazza PV (2004) Evidence for addiction-like behavior in the rat. Science 305:1014– 1017. 10.1126/science.1099020

Dickson PE, Miller MM, Calton MA, Bubier JA, Cook MN, Goldowitz D, Chesler EJ, Mittleman G (2016) Systems genetics of intravenous cocaine self-administration in the BXD recombinant inbred mouse panel. Psychopharmacology 233:701–714. 10.1007/s00213-015-4147-z

Dickson PE, Datta U, Wilcox TD, Auth AA, Ball RL, Dunn M, Fisher HS, Klein A, Leonardo MR, Roy TA, Saul MC, Bubier JA, Gagnon LH, Philip VM, Tarantino LM, Jentsch JD, Chesler EJ (2025) Behavioral variation across multiple phases of intravenous cocaine self-administration among genetically diverse mouse populations. Psychopharmacology 243:1513–1528. 10.1007/s00213-025-06904-w

Everitt BJ, Robbins TW (2005) Neural systems of reinforcement for drug addiction: from actions to habits to compulsion. Nat Neurosci 8:1481–1489. 10.1038/nn1579

Fernàndez-Castillo N, Cabana-Domínguez J, Corominas R, Cormand B (2022) Molecular genetics of cocaine use disorders in humans. Mol Psychiatry 27:624–639. 10.1038/s41380-021-01256-1

Gawin FH, Kleber HD (1986) Abstinence symptomatology and psychiatric diagnosis in cocaine abusers: clinical observations. Arch Gen Psychiatry 43:107–113. 10.1001/archpsyc.1986.01800020013003

Goldman D, Oroszi G, Ducci F (2005) The genetics of addictions: uncovering the genes. Nat Rev Genet 6:521–532. 10.1038/nrg1635

Griffiths RR, Wurster RM, Brady JV (1975) Discrete-trial choice procedure: effects of naloxone and methadone on choice between food and heroin. Pharmacol Rev 27:357–365

Grove RN, Schuster CR (1974) Suppression of cocaine self-administration by extinction and punishment. Pharmacol Biochem Behav 2:199–208. 10.1016/0091-3057(74)90053-7

Kassambara A, Mundt F (2020) factoextra: extract and visualize the results of multivariate data analyses. R package version 1.0.7. https://CRAN.R-project.org/package=factoextra

Keele GR (2023) Which mouse multiparental population is right for your study? The Collaborative Cross inbred strains, their F1 hybrids, or the Diversity Outbred population. G3 (Bethesda) 13:jkad027. 10.1093/g3journal/jkad027

Keele GR, Crouse WL, Kelada SNP, Valdar W (2019) Determinants of QTL mapping power in the realized Collaborative Cross. G3 (Bethesda) 9:1707–1727. 10.1534/g3.119.400194

Krasnova IN, Marchant NJ, Ladenheim B, McCoy MT, Panlilio LV, Bossert JM, Shaham Y, Cadet JL (2014) Incubation of methamphetamine and palatable food craving after punishment-induced abstinence. Neuropsychopharmacology 39:2008–2016. 10.1038/npp.2014.50

Lenoir M, Serre F, Cantin L, Ahmed SH (2007) Intense sweetness surpasses cocaine reward. PLoS One 2:e698. 10.1371/journal.pone.0000698

Lüscher C, Robbins TW, Everitt BJ (2020) The transition to compulsion in addiction. Nat Rev Neurosci 21:247–263. 10.1038/s41583-020-0289-z

Madsen HB, Ahmed SH (2015) Drug versus sweet reward: greater attraction to and preference for sweet versus drug cues. Addict Biol 20:433–444. 10.1111/adb.12134

McLellan AT, Lewis DC, O’Brien CP, Kleber HD (2000) Drug dependence, a chronic medical illness: implications for treatment, insurance, and outcomes evaluation. JAMA 284:1689–1695. 10.1001/jama.284.13.1689

Pelloux Y, Everitt BJ, Dickinson A (2007) Compulsive drug seeking by rats under punishment: effects of drug taking history. Psychopharmacology 194:127–137. 10.1007/s00213-007-0805-0

Pelloux Y, Murray JE, Everitt BJ (2015) Differential vulnerability to the punishment of cocaine related behaviours: effects of locus of punishment, cocaine taking history and alternative reinforcer availability. Psychopharmacology 232:125–134. 10.1007/s00213-014-3648-5

Pelloux Y, Minier-Toribio A, Hoots JK, Bossert JM, Shaham Y (2018) Opposite effects of basolateral amygdala inactivation on context-induced relapse to cocaine seeking after extinction versus punishment. J Neurosci 38:51–59. 10.1523/JNEUROSCI.2521-17.2017

Pierce RC, Fant B, Swinford-Jackson SE, Heller EA, Berrettini WH, Wimmer ME (2018) Environmental, genetic and epigenetic contributions to cocaine addiction. Neuropsychopharmacology 43:1471–1480. 10.1038/s41386-018-0008-x

R Core Team (2026) R: a language and environment for statistical computing. Version 4.5.2. R Foundation for Statistical Computing, Vienna, Austria. https://www.R-project.org/

Revelle W (2026) psych: procedures for psychological, psychometric, and personality research. R package version 2.6.3. Northwestern University, Evanston, Illinois. https://CRAN.R-project.org/package=psych

SAMHSA (2023) Key substance use and mental health indicators in the United States: results from the 2022 National Survey on Drug Use and Health (HHS Publication No. PEP23-07-01-006, NSDUH Series H-58). Substance Abuse and Mental Health Services Administration, U.S. Department of Health and Human Services. https://www.samhsa.gov/data/

Saul MC, Philip VM, Reinholdt LG, Center for Systems Neurogenetics of Addiction, Chesler EJ (2019) High-diversity mouse populations for complex traits. Trends Genet 35:501–514. 10.1016/j.tig.2019.04.003

Schoenrock SA, Kumar P, Gómez-A A et al (2020) Characterization of genetically complex Collaborative Cross mouse strains that model divergent locomotor activating and reinforcing properties of cocaine. Psychopharmacology 237:979–996. 10.1007/s00213-019-05429-3

Schoenrock SA, Gagnon L, Olson A, Leonardo M, Philip VM, He H, Reinholdt LG, Sukoff Rizzo SJ, Jentsch JD, Chesler EJ, Tarantino LM (2022) The Collaborative Cross strains and their founders vary widely in cocaine-induced behavioral sensitization. Front Behav Neurosci 16:886524. 10.3389/fnbeh.2022.886524

Schoenrock SA, Gaines CH, Kumar P, Khan S, Farrington J, Ferris MT, de Villena FP, Valdar W, Bubier JA, Tarantino LM (2025) Genetic mapping in Collaborative Cross mouse strains identifies loci that affect initial sensitivity to cocaine. Psychopharmacology 243:1471–1488. 10.1007/s00213-025-06901-z

Slosky LM, Pires A, Bai Y, Clark NB, Hauser ER, Gross JD, Porkka F, Zhou Y, Chen X, Pogorelov VM, Toth K, Wetsel WC, Barak LS, Caron MG (2022) Establishment of multi-stage intravenous self-administration paradigms in mice. Sci Rep 12:21422. 10.1038/s41598-022-24740-2

Soller M, Abu-Toamih Atamni HJ, Binenbaum I, Chatziioannou A, Iraqi FA (2019) Designing a QTL mapping study for implementation in the realized Collaborative Cross genetic reference population. Curr Protoc Mouse Biol 9:e66. 10.1002/cpmo.66

Spanagel R (2017) Animal models of addiction. Dialogues Clin Neurosci 19:247–258. 10.31887/DCNS.2017.19.3/rspanagel

Sun J, Kranzler HR, Gelernter J, Bi J (2020) A genome-wide association study of cocaine use disorder accounting for phenotypic heterogeneity and gene–environment interaction. J Psychiatry Neurosci 45:34–44. 10.1503/jpn.180098

Valles G, Huebschman JL, Chow E, Kelly C, Guo Y, Smith LN (2022) Jugular vein catheter design and cocaine self-administration using mice: a comprehensive method. Front Behav Neurosci 16:880845. 10.3389/fnbeh.2022.880845

Vanderschuren LJ, Everitt BJ (2004) Drug seeking becomes compulsive after prolonged cocaine self-administration. Science 305:1017–1019. 10.1126/science.1098975

Venniro M, Shaham Y (2020) An operant social self-administration and choice model in rats. Nat Protoc 15:1542– 1559. 10.1038/s41596-020-0296-6

Venniro M, Zhang M, Caprioli D et al (2018) Volitional social interaction prevents drug addiction in rat models. Nat Neurosci 21:1520–1529. 10.1038/s41593-018-0246-6

Venniro M, Banks ML, Heilig M, Epstein DH, Shaham Y (2020) Improving translation of animal models of addiction and relapse by reverse translation. Nat Rev Neurosci 21:625–643. 10.1038/s41583-020-0378-z

Venniro M, Panlilio LV, Epstein DH, Shaham Y (2021) The protective effect of operant social reward on cocaine self-administration, choice, and relapse is dependent on delay and effort for the social reward. Neuropsychopharmacology 46:2350–2357. 10.1038/s41386-021-01148-6

Wei T, Simko V (2021) R package ‘corrplot’: visualization of a correlation matrix. Version 0.92. https://github.com/taiyun/corrplot

Wickham H (2016) ggplot2: elegant graphics for data analysis. Springer, New York. https://ggplot2.tidyverse.org

