## Supplement for "Genetic variation in response to changes in reward value of cocaine in mice"

**Supplementary Figures**

Strain-level summaries that accompany the main-text figures. In all panels the four strains highlighted in the main figures (CC037, CC084, CC027, CC007) are colored; all other strains are gray.

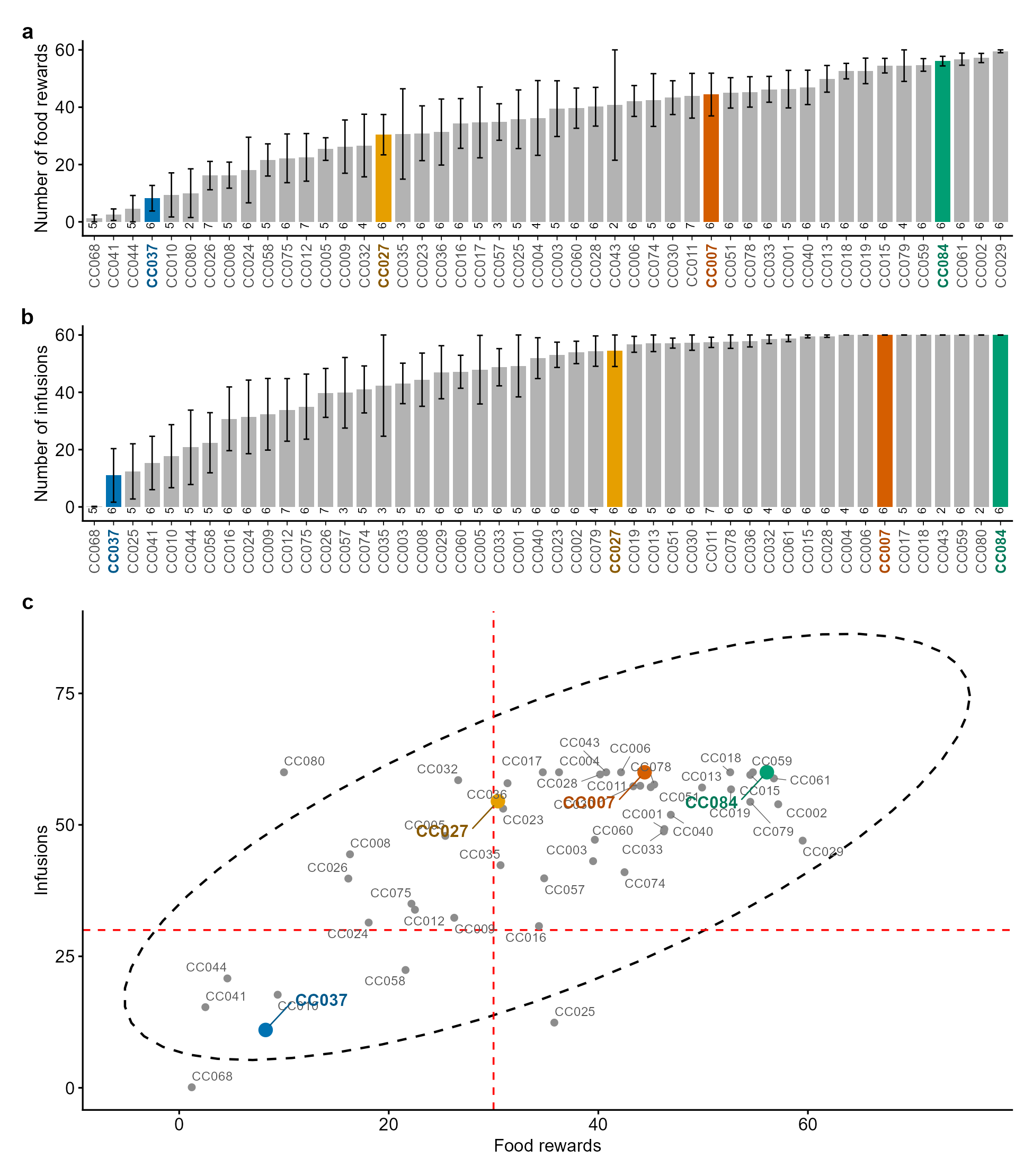

**Fig. S1** Strain differences in food and drug training and the relationship between food rewards and drug infusions

(a) Mean (± SEM) number of food rewards earned during the final two sessions of food training (Day 22–23). Strains are ordered by their mean number of rewards, and sample sizes for each strain are displayed below the x-axis. (b) Mean (± SEM) number of drug infusions earned during the final two sessions of drug self-administration training before delayed choice (Day 37–38). Strains are ordered by mean values, and sample sizes are shown below the x-axis. (c) Relationship between strain-level mean food rewards and drug infusions. Each point represents a strain, with strain abbreviations shown as text labels. Dashed red lines mark 30 food rewards (vertical) and 30 drug infusions (horizontal). A single 95% confidence ellipse calculated across all strains provides an overall summary of the bivariate distribution. In all panels, the four strains highlighted in Figs. 1–3 are colored and all other strains are shown in gray

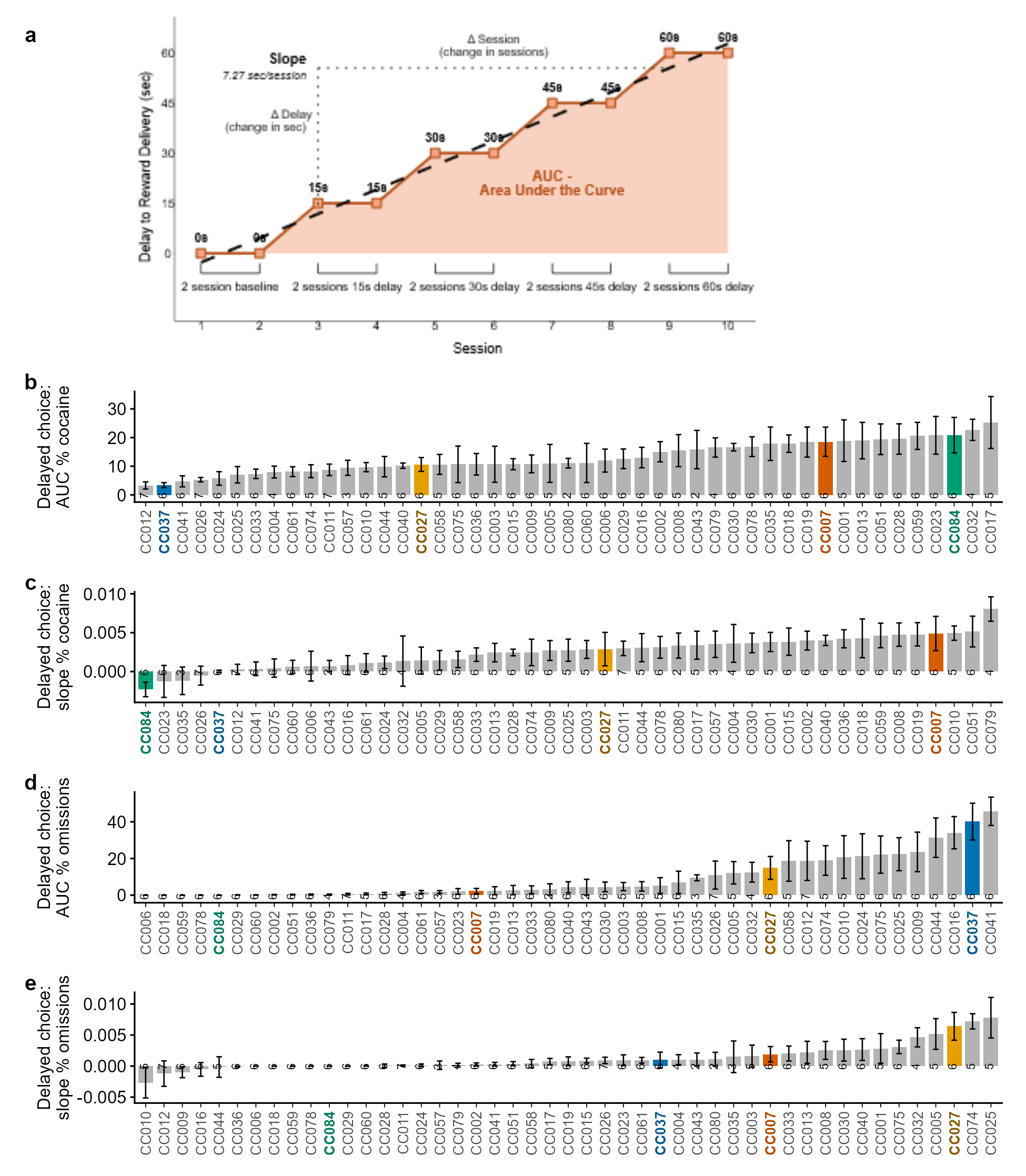

**Fig. S2** Strain differences in delayed cocaine–food choice behavior

(a) Schematic of the cocaine–food choice protocol across sessions, depicting the delay schedule (0, 15, 30, 45, 60 s) and illustrating how AUC and slope are derived from the resulting choice-behavior curves. (b) Mean (± SEM) area under the curve (AUC) for Percent Cocaine Choice, calculated as cocaine-lever presses as a percentage of total trials across reward delays. (c) Mean (± SEM) slope of Percent Cocaine Choice. Positive slopes indicate increased cocaine preference with longer delays, whereas negative slopes indicate declining cocaine choice. (d) Mean (± SEM) AUC for Percent Omissions, calculated as omissions divided by total trials (%), reflecting overall disengagement. (e) Mean (± SEM) slope of Percent Omissions across reward delays. Positive slopes indicate increasing disengagement with longer delays, whereas negative slopes reflect improved trial completion. (b–e) Strains are ordered by mean values; sample sizes are shown below the x-axis. The four strains highlighted in Fig. 1 are colored and all other strains are shown in gray

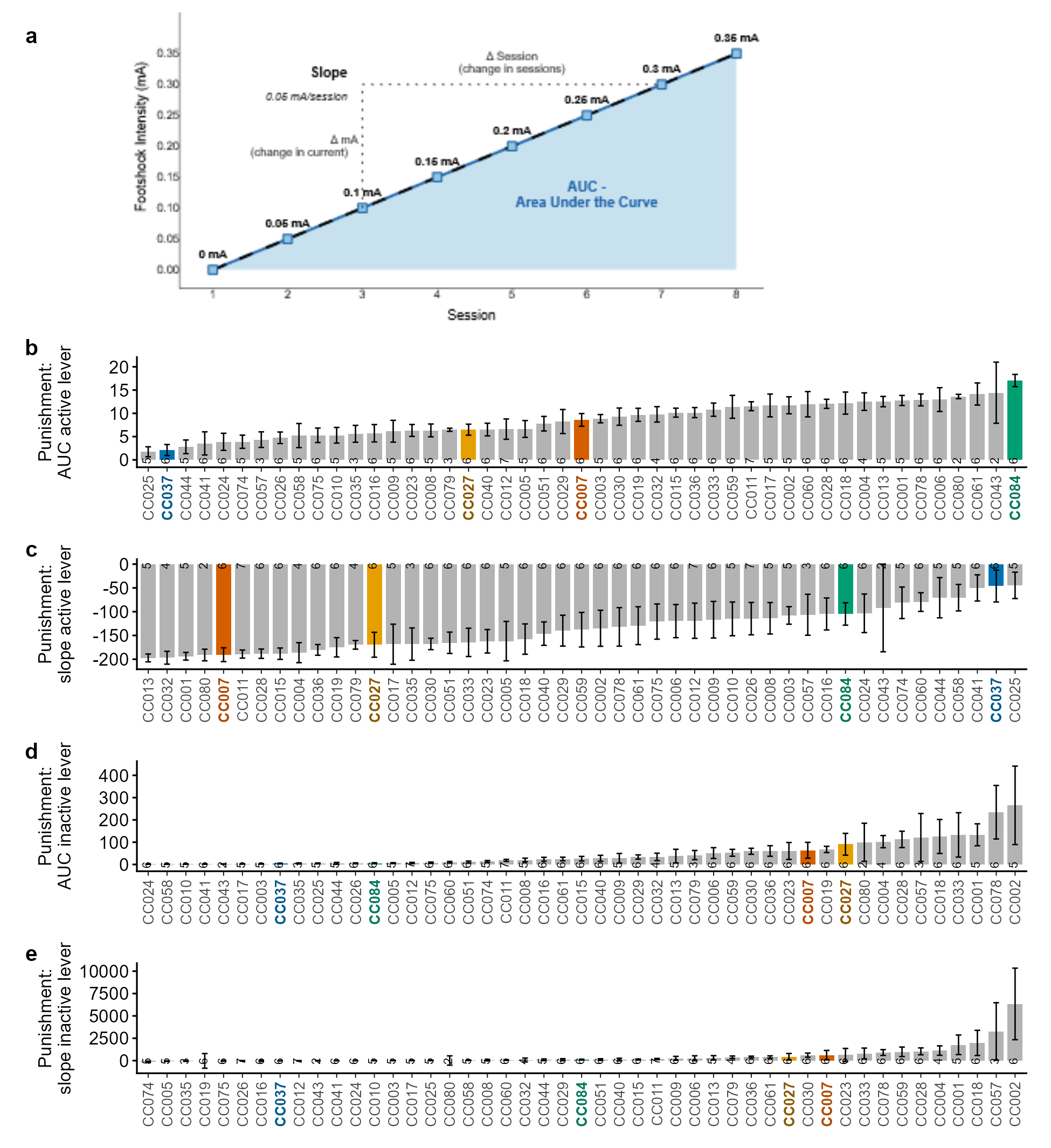

**Fig. S3** Strain differences in responding during the shock-punishment procedure

(a) Schematic of the punishment protocol across sessions, depicting the footshock schedule (0–0.35 mA) and illustrating how AUC and slope are derived from the resulting punishment curves. (b) Mean (± SEM) area under the curve (AUC) of Active Lever Presses, reflecting reinforced responses integrated across shock intensities and indexing overall punishment sensitivity. (c) Mean (± SEM) slope of Active Lever Presses across shock intensities. More negative slopes indicate greater punishment sensitivity, whereas shallower slopes indicate resistance to punishment. (d) Mean (± SEM) AUC of Inactive Lever Presses, reflecting non-reinforced behavioral activation. (e) Mean (± SEM) slope of Inactive Lever Presses across shock intensities. Positive slopes indicate increased disinhibition or perseveration, whereas negative slopes indicate suppression of responding. (b–e) Strains are ordered by mean values; sample sizes are shown below the x-axis. The four strains highlighted in Fig. 1 are colored and all other strains are shown in gray

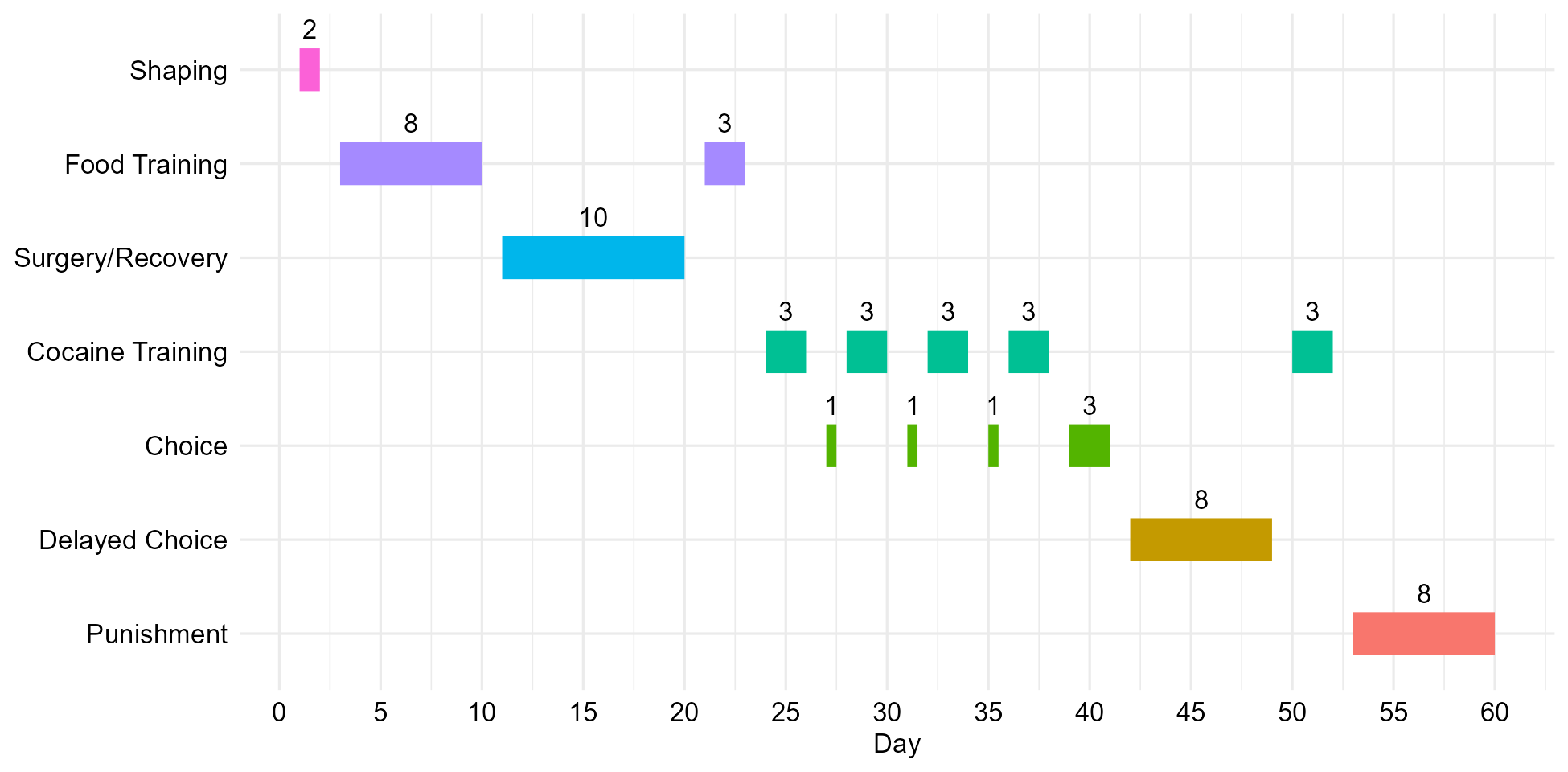

**Fig. S4** Timeline of the experimental protocol

Each bar spans the days on which a phase of the procedure was run (Days 1–60), and the number above each bar is the length of that block in days. Mice completed shaping and food training, followed by surgery and recovery. Food training then resumed, and cocaine self-administration training began, interleaved with choice sessions. Reward delays were then introduced (delayed choice, Days 42–49), followed by a final block of cocaine training (Days 50–52) and the punishment procedure, in which footshock intensity increased across sessions (Days 53–60)
